# Identifying sequence signatures predictive of mRNA display enrichment timing

**DOI:** 10.64898/2026.12.21.775692

**Authors:** Ye Yuan, Yangbo Xiao, Zhe Li, Kaiqiang Hu, Pengfei Gao, Pengwei Pan, Fang He

**Affiliations:** Generative Biology, Pharmaron Beijing Co., Ltd.; In Vitro Biology, Pharmaron Beijing Co., Ltd.

**Keywords:** mRNA display, sequence signature analysis, k-mer analysis, protein language model, directed evolution

## Abstract

Final-round abundance ranks the endpoint of an mRNA-display selection but omits when candidates gained or lost representation. Relating this selection history to peptide sequence could reveal recurring patterns that endpoint rankings miss. We tested whether sequence predicts early versus later peaks in relative abundance and which features carry that prediction. In our in-house seven-round selection against complement C5, a protein involved in innate immune defense, we grouped closely related peptides to combine their counts and prevent related variants from being split between training and testing. After excluding low-count groups, short sequence patterns and their locations improved ranking beyond amino-acid composition. A model using three-residue patterns at specific positions distinguished early from later peaks in groups excluded from fitting (average precision 0.253; p < 0.005). To test recurrence beyond this campaign, we applied the fitted model unchanged to a second, independently conducted C5 selection. Ranking remained detectable after excluding close sequence matches, and prominent patterns retained their early/later associations. In a published dataset for the hepatocyte growth factor receptor (MET), the same workflow detected sequence–timing associations despite differences in library design and cyclization chemistry. A motif associated with later peaks matched the core of a confirmed MET-binding family that remained prominent in late rounds. To explore experimental relevance, we compared the model’s timing score—the output used to rank later-peak tendency—with apparent affinity measured by surface plasmon resonance in 13 manually nominated peptides. Timing and final-round abundance each showed a positive descriptive affinity association (Spearman rho = 0.390 and 0.473), while their mutual rank association was small (rho = *−*0.038). Together, these results show that timing analysis can recover interpretable sequence signatures across distinct mRNA-display systems and motivate testing peak timing alongside final-round abundance for candidate prioritization.

## 1 Introduction

In mRNA display, peptides undergo successive rounds of target binding and amplification. Final-round abundance identifies which candidates dominate at the endpoint, while sequencing each round reveals when they gain or lose their share of the pool. Some candidates peak early and then decline; others reach their greatest relative abundance later. Relating these trajectories to sequence could identify recurring features of the selection process that a final-round ranking misses. The purpose is not to recover peak timing already visible in the counts, but to explain that history in sequence terms.

Timing reflects the selection process rather than binding alone. In phage display, amplification preferences can concentrate library diversity [1], and amplification-driven enrichment can exceed affinity-based selection [2]. In mRNA display against arginine methyltransferases, a dominant group of related but weakly active peptides contrasted with potent inhibitors recovered by retaining broader sequence diversity [3]. These observations motivate examining sequence-associated selection history without assuming that the most abundant or latest-peaking candidates are necessarily the strongest binders.

EasyDIVER+ calculates per-sequence enrichment across rounds and selection/control samples [4]. Chen and colleagues examine selection dynamics through frequency changes, positional sequence properties and sequence-space maps built with pretrained protein-language models [5]. These models encode sequences as numerical representations, offering information that may not be captured by explicit residue counts or short patterns. Describing observed selection patterns does not by itself establish whether a sequence–timing relationship predicts beyond the examples used to fit a model. Here, we ask whether sequence alone predicts early versus later peaks in candidates excluded from fitting, which features carry that prediction, and whether a fitted score transfers to another campaign. Comparing amino-acid composition, short patterns with or without position, and pretrained sequence representations tests both predictive information and how readily it can be expressed through recognizable sequence features.

We first analyze a seven-round selection against complement C5 (C5), termed the **original C5 series**, then test transfer to a second, independently conducted selection against the same target, termed the **independent C5 replicate**. For analysis, closely related sequence variants form **families**: analytical groups whose member counts are combined and whose variants remain together during model evaluation. Finally, we explore whether the model’s **timing score**, the sequence-derived output used to rank later-peak tendency, relates to peptide affinity measured by surface plasmon resonance (SPR). This experimental connection motivates evaluating timing alongside final-round abundance for candidate prioritization.

## 2 A workflow for identifying timing-associated sequence signatures

The workflow connects three views of a selection: measured trajectories, prediction from sequence, and the sequence patterns carrying that prediction (Figure 1). Counts define the timing target; sequences are the only model inputs. Keeping related variants together during evaluation lets us ask whether the learned relationship extends beyond the families used in fitting. The following settings define the C5 demonstration; implementation and robustness details are supplied in the Supplementary Methods.

**Figure 1:**
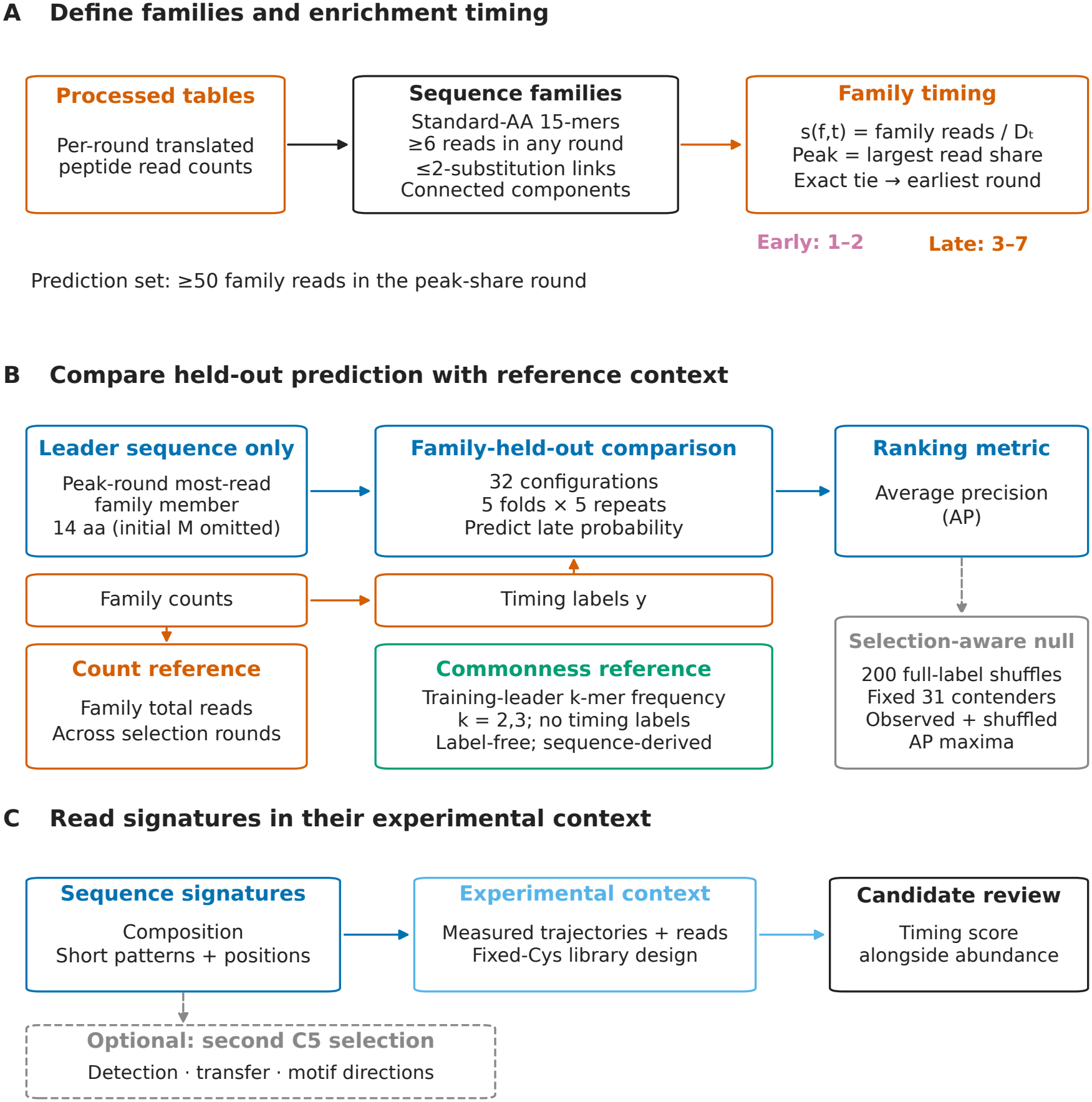
From selection history to sequence signatures. **A,** Family read shares define early (rounds 1–2) or later (3–7) peaks. Six-read sequence inclusion precedes grouping; 50-read family eligibility follows timing, with the round denominator fixed. **B,** Leader sequences enter repeated family-separated prediction. Counts supply timing labels and the count reference, not sequence-model features; commonness uses training-leader sequences without labels. Screening is assessed over the same 31 observed and shuffled contenders. **C,** Composition, short patterns and positions identify the information carrying prediction and connect it to experimental context. One round-resolved series suffices; a second selection tests transfer. Associations inform interpretation, not binding predictions or demonstrated candidate-selection benefit.

### 2.1 Grouping and timing definition

We construct families from 15-residue sequences containing standard amino acids and observed with at least six reads in one round. Sequences differing by at most two substitutions are linked, and each connected group forms a family. This combines sparse counts from related variants and prevents close relatives from appearing on opposite sides of the prediction test.

For family f in round t, c(f,t) is the sum of its members’ peptide counts. We normalize this by the round’s total assigned to 15-residue, stop-free peptides, D_t:

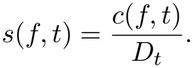

The peak round maximizes this share, with ties assigned to the earliest round. We label peaks in rounds 1–2 as early and those in rounds 3–7 as later. This binary target avoids sparsely populated individual later-round classes. It describes the location of the peak, not the onset of enrichment.

Families enter prediction analysis when they have at least 50 reads in their peak-share round. This is separate from the six-read sequence filter used before grouping; D_t stays fixed under either filter. Each family is represented by its leader, the member with the most reads in that peak round. Supplementary Methods detail the denominator and representative tie rules.

### 2.2 Compare models and evaluate held-out ranking

We compare 32 model configurations to test how much sequence context supports timing prediction. They span classical sequence scores, composition and position-specific logistic models, gradient-boosted trees, small neural networks and pretrained protein-language-model representations with logistic classifiers. The latter use ESM-2 as a fixed (frozen) sequence encoder: its parameters are not updated with timing labels. All configurations and feature counts are supplied in Supplementary Methods.

Leader inputs omit the initial methionine, leaving 14 residues. Amino-acid composition records the fraction of each residue type. We refer to contiguous short sequence patterns as **motifs**, calling two- and three-residue patterns **dimers** and **trimers**, respectively. Position-free counts record how often each pattern occurs, whereas position-specific indicators record its occurrence at particular locations. This comparison asks whether residue content, local order or placement carries timing information.

For each fitting seed (a fixed random-number setting), each configuration undergoes five-fold cross-validation: four subsets train the model and the remaining subset tests it, rotating until every family has a prediction from a model that excluded it. Repeating this five times gives 25 fits and five held-out predictions per family. Related variants remain in the same subset. We rank families by predicted later-peak probability, the timing score, and assess average precision (AP), which summarizes precision across increasing recall of the later class. The score concerns timing, not binding. Overall AP is computed separately for each repeat and then averaged.

We select the configuration with the highest overall AP averaged across repeats and fitting seeds, with tie rules in the supplement. This selects an L2-regularized logistic regression using trimers at each of 12 start positions, with inverse regularization strength C = 0.1. L2 regularization limits coefficient magnitude; C controls the inverse penalty strength. We use this interpretable model for the sequence-signature analysis.

To assess whether prediction varies with count support, we evaluate fixed peak-round read bands: 50–199, 200–999 and at least 1,000 reads. Within-band AP pools predictions across repeats, allowing evaluation among families with similar read counts. We also test stricter separation by keeping families with leaders within three or four substitutions together in training or testing. A contrasting **subfamily** procedure splits parent families into smaller groups linked within one substitution, retaining the parent’s timing label; subfamilies of one parent can appear on opposite sides of training and testing. These checks assess how relatedness and the analytical unit affect prediction; construction details are in the supplement.

### 2.3 Test prediction against shuffled references

We shuffle timing labels across all eligible families (full-label shuffling), refit the models and recalculate AP. To account for screening among a fixed set of models, we take the largest mean AP across repeated evaluations among the same 31 contenders in both the observed and shuffled analyses. The distribution of shuffled maxima provides a reference for the best observed model; its 95th percentile is the selection-aware threshold. Individual-model tests instead compare one configuration with its own shuffled APs. The supplement records the fitting conventions and why one of the 32 configurations is excluded; this statistic does not cover every choice in the analysis workflow.

Let m_obs be the observed statistic and m_b its value in shuffle b. With B = 200 shuffles, we calculate

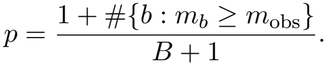

The minimum is 1/201, reported as p < 0.005; it means no shuffled statistic reached the observed value.

For transfer between populations, we fit on all training families and apply the model unchanged to the test population. We hold these test scores fixed while shuffling only the test labels. This tests ranking at the test population’s own later-class fraction. It differs from whole-population label shuffling and model refitting used for the within-selection read-band evaluations; comparisons retain that distinction.

### 2.4 Put sequence prediction in context

Two references address different explanations for a ranking. Family total reads across rounds provide a count-based comparison: how readily does abundance recover the timing label? A label-free commonness score instead measures how frequent a leader’s dimer or trimer patterns are among training leaders. Commonness is calculated without timing labels or read weighting, so it asks whether prediction reflects more than frequently occurring local patterns.

We evaluate these rankings with the same cross-validation groups and shared label shuffles. We also calculate AP within ten commonness groups and the three read bands, averaging group APs with weights proportional to their numbers of evaluated prediction rows. Each family contributes one row per repeat. These comparisons separate ranking within similar-commonness or similar-count populations from differences between populations. Conditional count replay resamples observed family counts to assess sensitivity of timing labels to sampling variability. Full reference and replay definitions are in the supplement.

### 2.5 Interpret and test the sequence representation

Logistic coefficients associate each pattern and position with earlier or later timing. We summarize them over the 25 cross-validation fits, both at individual positions and after summing over positions within each fit. Positive weights associate with later peaks. For reading motif placements, peptide coordinates include the initial methionine.

Composition-only, position-free and position-specific models identify which level of sequence detail improves ranking. The **full model** uses all position-specific trimer indicators. We remove its leading motifs to assess changes in performance, or combine composition with the selected top 100 motifs at their positions. This motif list is chosen from all full-model fits and reused across reduced-model splits: it is a retrospective interpretation analysis, not prospective feature-selection validation. Paired family bootstrap comparisons resample families, carrying their repeat/model predictions together, and use 2,000 shared resamples to describe differences between representations. Detailed fitting checks are documented in the supplement.

Before final evaluation, a seven-component assessment was specified to require success in overall ranking, each of the three read bands, each of the two commonness-matched evaluations, and improvement in probability-prediction error relative to a constant predictor assigning every family the overall later-class fraction. All seven components had to exceed their respective thresholds; passing the overall ranking alone was insufficient. The exact metrics and thresholds are supplied in Supplementary Table S1.

## 3 Does sequence predict enrichment timing?

### 3.1 A detectable sequence signal

In the original C5 series introduced above, dibromoxylene (DBX) was used to cyclize paired cysteines in a mixture of four library designs, with cysteine pairs at residues (4,13), (5,12), (6,11) or (7,10), counted from the initial methionine. The sequencing data produced 136,121 families, of which 2,933 (2.2%) passed the 50-read prediction filter. Among these, 359 (12.2%) peaked later.

The selected position-specific trimer model achieved AP **0.2526**, above the selection-aware shuffled threshold of **0.1450** (p < 0.005). Sequence therefore carries detectable information about peak timing, even when related variants are kept together in training or testing. The corresponding dimer model performed similarly, at AP 0.2525. Before interpreting the features, we examine how this prediction varies with read support.

Keeping families together matters. The smaller-unit subfamily procedure gave the selected model AP 0.3918, while stricter separation of family leaders at three and four substitutions retained APs of 0.2483 and 0.2257. The latter results support prediction beyond the closest variants. The former procedure changes representatives and prediction units as well as separation, so its higher AP is not an isolated estimate of leakage. Detailed construction and filter comparisons are in the Supplementary Methods.

### 3.2 Read support defines the demonstrated performance

Later peaks were concentrated among families with stronger read support: their fractions were 0.9%, 3.6% and 41.7% in the 50–199, 200–999 and 1000+ bands. Larger families were also more often later-peaking (Figure 2C; Supplementary Table S8). An overall ranking could therefore conceal large differences across the analyzed population. We therefore evaluated prediction within each read band and compared it with count-based and sequence-commonness rankings to identify where the sequence signal was detectable.

**Figure 2:**
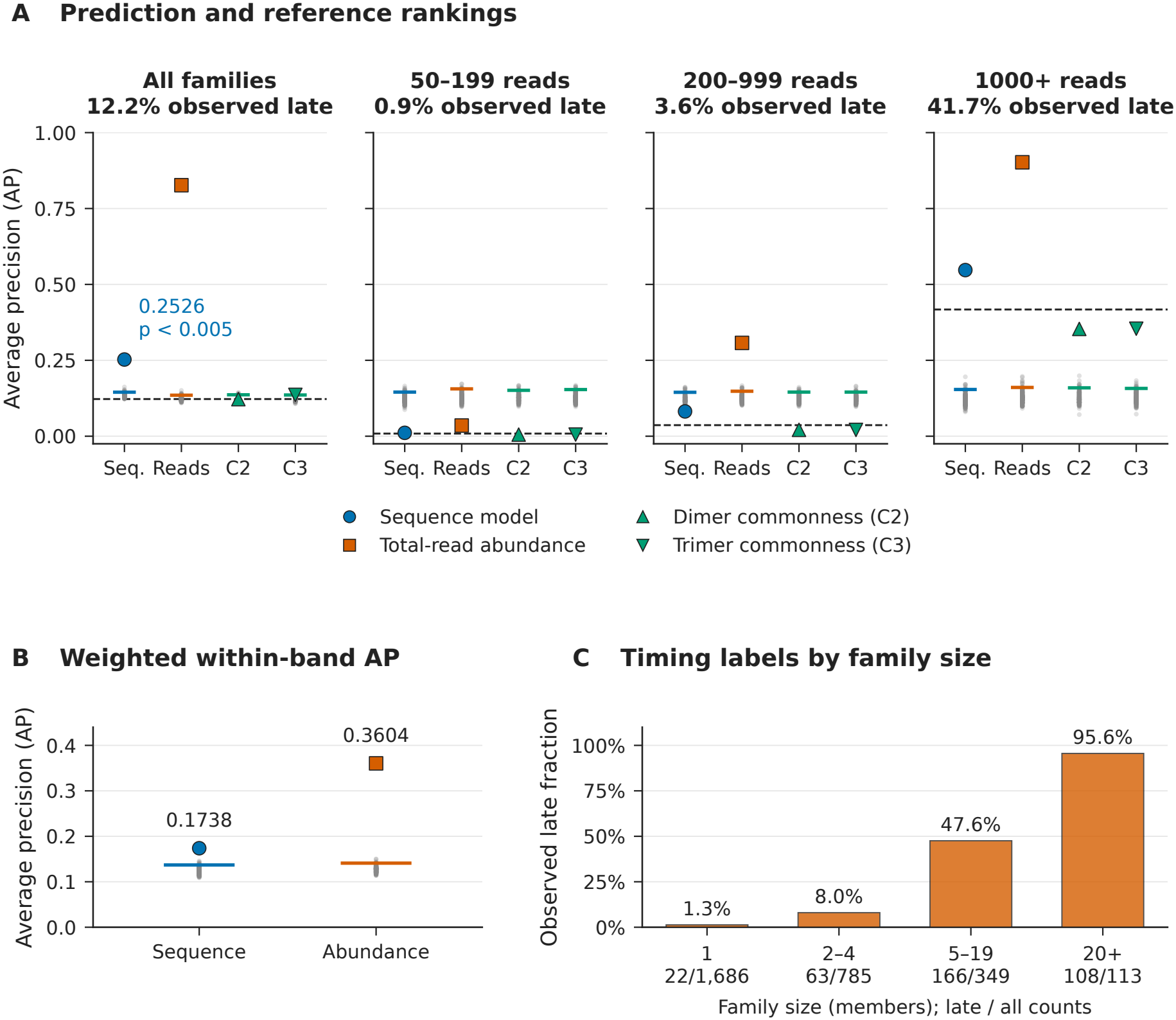
Prediction and count/commonness context. **A,** Overall and peak-round read-band APs. Gray dots show 200 shuffled APs, colored ticks their p95 thresholds and dashed lines observed later-class fractions. The model’s overall threshold accounts for screening; its band thresholds use full-label shuffling and refitting, not each band’s class fraction. Reference thresholds use their own shuffled rankings. **B,** Row-weighted within-band APs for sequence and family total reads. **C,** Family counts and later-class fractions by family size. Counts define timing and the abundance reference but are not model inputs. Commonness uses training-leader sequences without timing labels. AP denotes average precision; p95 denotes the shuffled 95th percentile, not a confidence interval.

Prediction was strongest in the 1000+ band: AP 0.5472 exceeded its full-label shuffled threshold of 0.1539. APs of 0.0817 and 0.0111 in the two lower bands did not exceed their corresponding thresholds of 0.1446 and 0.1453. This uneven performance also explains the original seven-component assessment: five of the seven components passed, but both lower read-band components failed, so the assessment was negative (Supplementary Table S1).

Family total reads ranked the count-derived timing label more strongly than sequence, with overall AP **0.827**. The row-weighted within-band comparison likewise favored abundance, **0.360 versus 0.174** (Figure 2). Counts define both timing and this reference; the comparison calibrates the size of the sequence signal rather than supplying an independent explanation of timing.

A sequence model might favor patterns simply because they are common among training leaders. We therefore compared prediction with label-free pattern-frequency rankings and evaluated it within groups of similar commonness. Within groups matched on dimer or trimer commonness, sequence-model APs of 0.2541 and 0.2523 remained above their corresponding shuffled thresholds (Supplementary Table S1). This supports timing-associated information beyond measured local-pattern frequency, rather than treating commonness as the whole signal.

Together, these results establish a sequence-associated timing signal while defining its demonstrated read-support range. We next ask which patterns carry the ranking and whether the learned relationship extends beyond the original sequence population.

## 4 What sequence information carries the signal?

To interpret the ranking, we move from broad composition to local patterns and their positions, then examine whether a small set dominates the prediction. This turns a detectable sequence–timing relationship into a description of the features carrying it.

### 4.1 Composition, patterns and positions

Amino-acid composition alone reached AP **0.1913**. Counting short patterns without positions increased it to **0.2193**, and retaining their positions increased it to **0.2526** (Table 1, Figure 3). Both levels of local sequence information therefore improved the original-series ranking. Paired family-bootstrap comparisons supported both increments (Figure 3). These comparisons describe the analyzed families and configurations selected from these data.

**Figure 3:**
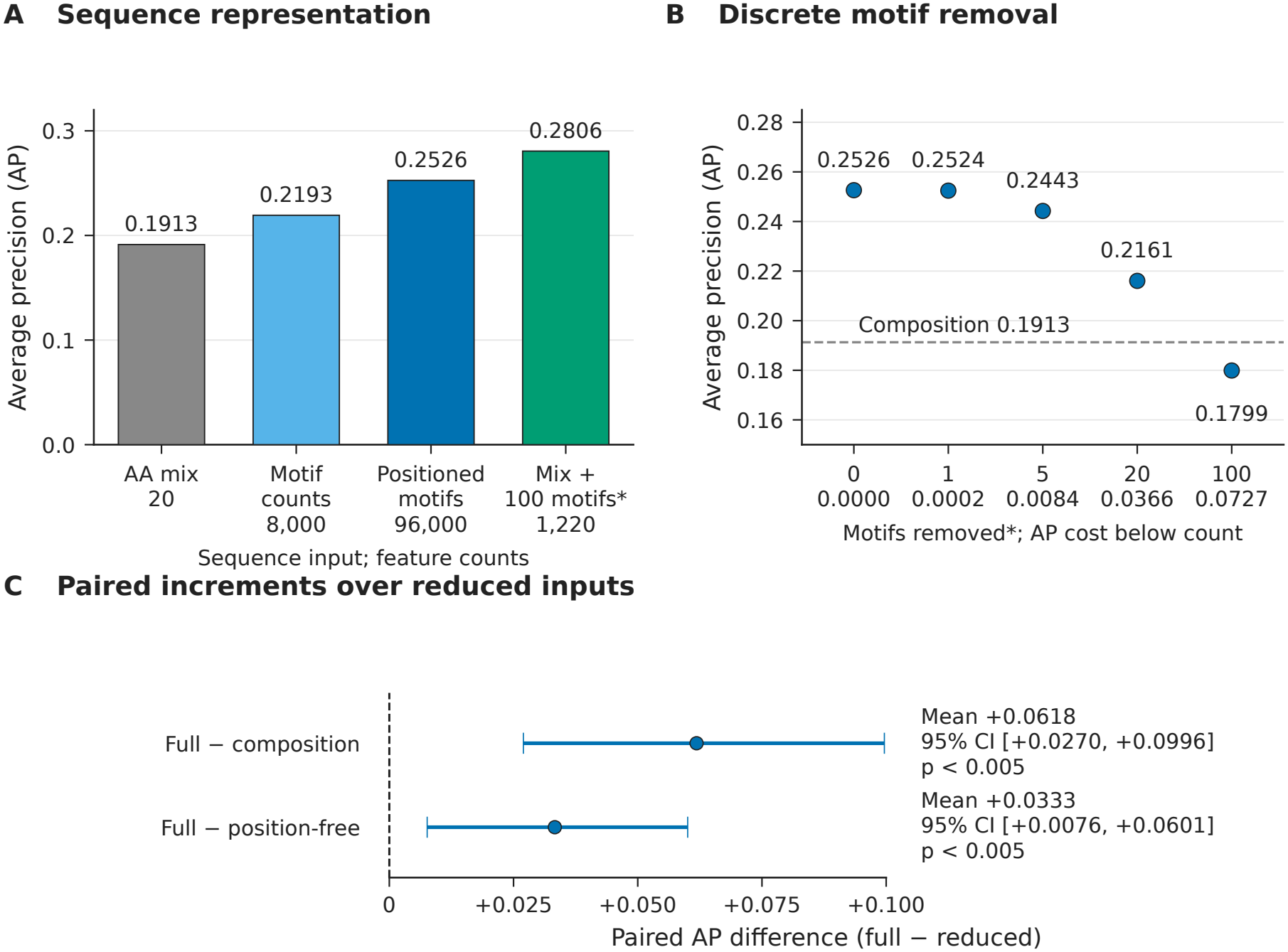
Composition, positioned patterns and distributed information. **A,** Held-out AP and feature counts for four representations. **B,** AP after removing all positional indicators of the leading 0, 1, 5, 20 or 100 motifs; the second tick-label row gives paired-repeat AP cost. **C,** Paired family-bootstrap mean AP increments with percentile 95% intervals from 2,000 resamples; these are not error bars for individual APs. The observed increment over composition is 0.0613; its bootstrap mean is 0.0618. Asterisks mark the retrospective motif list: label-informed across all 25 full-model fits and reused across splits, not selected separately within each training fold.

**Table 1:** Ranking with different sequence inputs. Reduced-input rows use the best evaluated configuration in each class. The top-100 list was selected retrospectively through the full model’s weights; the combined model’s AP is not prospective feature-selection validation. Δ AP is the difference from the full positioned-trimer model (0.2526).

| **representation** | **features** | **AP** | Δ **AP vs full** |
|---|---|---|---|
| amino-acid composition | 20 | 0.1913 | −0.0613 |
| short-motif counts without positions | 8,000 | 0.2193 | −0.0333 |
| short motifs at specific positions | 96,000 | 0.2526 | — |
| composition + top-100 positioned motifs | 1,220 | 0.2806 | +0.0280 |

Removing the leading motif barely changed ranking performance: its AP cost was 0.0002, whereas removing the top 20 or 100 cost 0.0366 or 0.0727. Removing the top 100 reduced AP to 0.1799, near the composition-only result. Conversely, combining composition with those 100 positioned motifs reached AP 0.2806 using 1,220 features. These retrospective comparisons show that larger selected sets affect the ranking more than the leading motif alone; overlapping patterns can retain related information after individual removals. Supplementary Methods report the full set of motif-removal comparisons and describe their evaluation.

### 4.2 Interpretable motifs in library context

The leading motif weights make the statistical relationship concrete (Table 2). GCR, EFP and ARW were among the strongest later-associated motifs, while WEC, RWE and ECP were among the strongest earlier-associated motifs. Coefficients are summed across positions and averaged over 25 fits; positive and negative signs indicate association with later and earlier peaks. We report their standard deviation (SD) and count appearances among the top 20 weights in each timing direction. C denotes cysteine.

**Table 2:** Leading motifs in each timing direction. Weights are means of position-summed coefficients; SD denotes standard deviation, and top-20 appearances count fits in which a motif ranked among the 20 leading weights in its direction. Both summarize variation across 25 fits. Every listed motif ranked among the 20 leading weights in its direction in all 25 fits.

| **late top-5 trimer** | **mean weight** | **SD** |
|---|---|---|
| GCR | +0.805 | 0.099 |
| EFP | +0.771 | 0.093 |
| ARW | +0.724 | 0.122 |
| EYP | +0.646 | 0.100 |
| RIC | +0.601 | 0.070 |
| **early top-5 trimer** | **mean weight** | **SD** |
| WEC | −1.136 | 0.046 |
| RWE | −0.998 | 0.146 |
| ECP | −0.769 | 0.073 |
| TRW | −0.490 | 0.083 |
| PRW | −0.415 | 0.062 |

Position-level coefficients reveal where these patterns contribute most strongly (Figure 4). GCR’s strongest later-associated placement was at residues 3–5, with cysteine at position 4. WEC and ECP had their strongest earlier-associated placements at residues 4–6 and 5–7, both with cysteine at position 6. The mean coefficients were +0.6492, *−*0.3498 and *−*0.3463. These locations connect the learned features to fixed cysteine placements in the library, providing concrete design context without establishing a cyclization or binding mechanism. Other placements also contribute.

**Figure 4:**
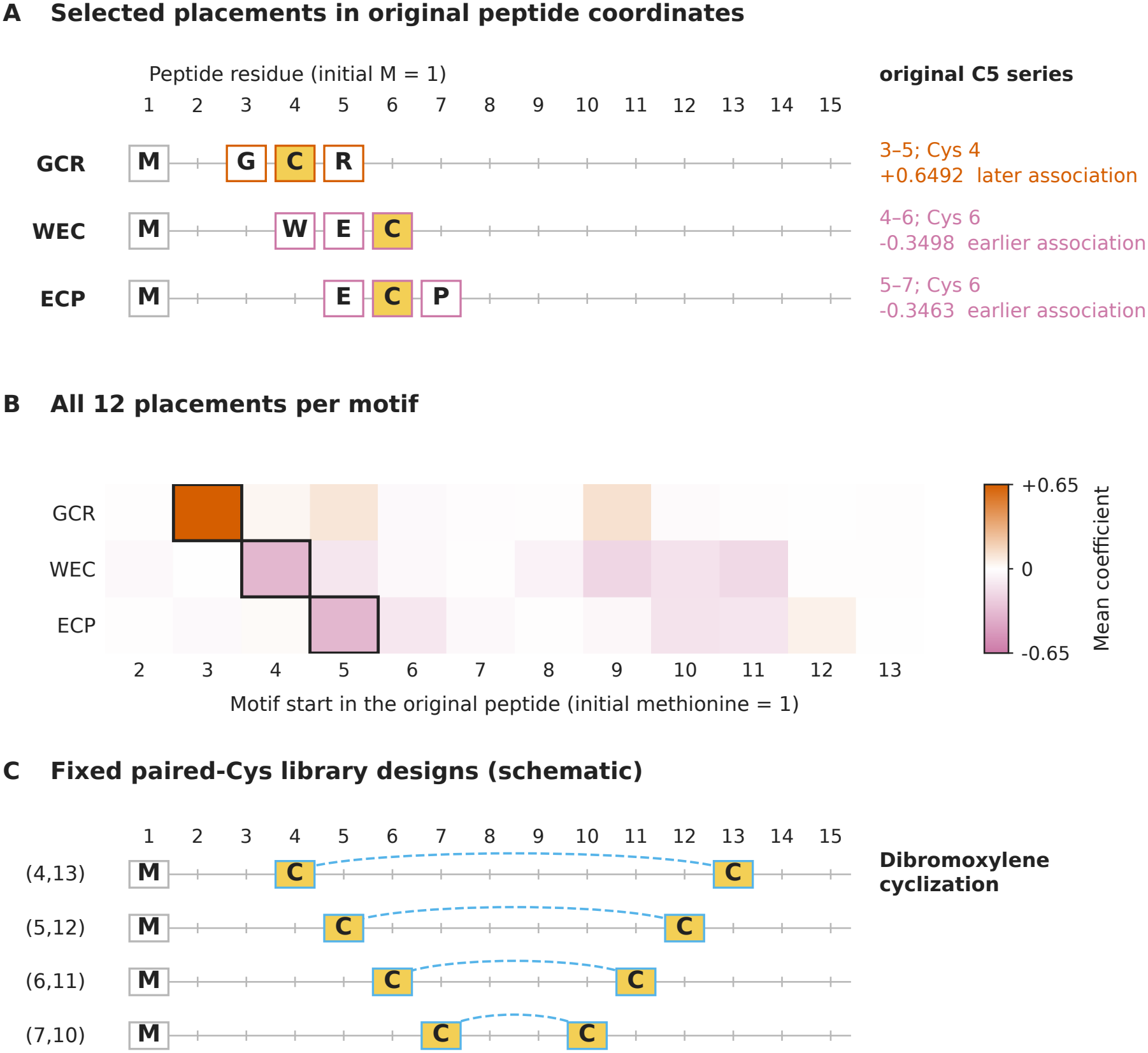
Positioned motifs and library design. **A,** Strongest signed placements of GCR, WEC and ECP, showing only the initial methionine and motif residues. **B,** Mean coefficients over 25 fits for all 12 placements; outlines mark the selected strongest signed placements. Negative and positive colors associate with earlier and later peaks. **C,** The four fixed cysteine-pair designs, showing known methionine (M) and cysteine (C) positions only; other residues are unspecified. Arcs are schematic pairings, not molecular structures. Peptide coordinates include the initial methionine; yellow marks cysteine. These examples connect motifs to design context, not measured within-design or cyclization-efficiency effects.

Leading motifs recurred across fits, while the full ranking varied. The Supplementary Methods provide overlap and weight-correlation measures. To test ranking beyond the training population, we next transfer the learned representation between read bands and then between selections.

### 4.3 A bridge between read-support populations

The clearest comparison with §3.2 uses the same test families: those with 200–999 reads. In §3.2, each model trained on families from all read bands, excluding the families it tested, and the middle-band AP was 0.0817, below its shuffled cutoff of 0.1446. For a random ranking, average precision is roughly the fraction of families that peak later, so detecting later peaks is harder when they are rare. The §3.2 reference shuffles labels across all eligible families and refits the model: this preserves the overall later-class fraction (12.2%) but not the middle band’s observed 3.6%, and the cutoff is the 95th percentile of the resulting shuffled APs, not the later-peak fraction itself.

Training only on 1000+ families and testing on the same 200–999 families gave AP 0.1237, above a cutoff of 0.0582 (Figure 5; Supplementary Table S9). That reference keeps the scores fixed and shuffles labels only within the test band, preserving its 3.6% later-peak fraction. The two analyses differ in training families, in whether scores come from repeated held-out fits or a single fit, and in the shuffled reference, so the comparison does not isolate which change accounts for the different results. Training on 200–999 families and testing on 1000+ families instead gave AP 0.6685 against a cutoff of 0.4491; this direction tests the highest band, where 41.7% peaked later, not the middle band. Both directions gave p < 0.005, but neither transfer into the lowest band cleared its cutoff. The middle-band transfer detects ranking by that particular fitted score under its own reference; it does not replace the prespecified read-band tests, in which both lower bands fell short, so the seven-component assessment remained negative (Supplementary Table S1). We next test whether the relationship extends beyond one selection campaign.

**Figure 5:**
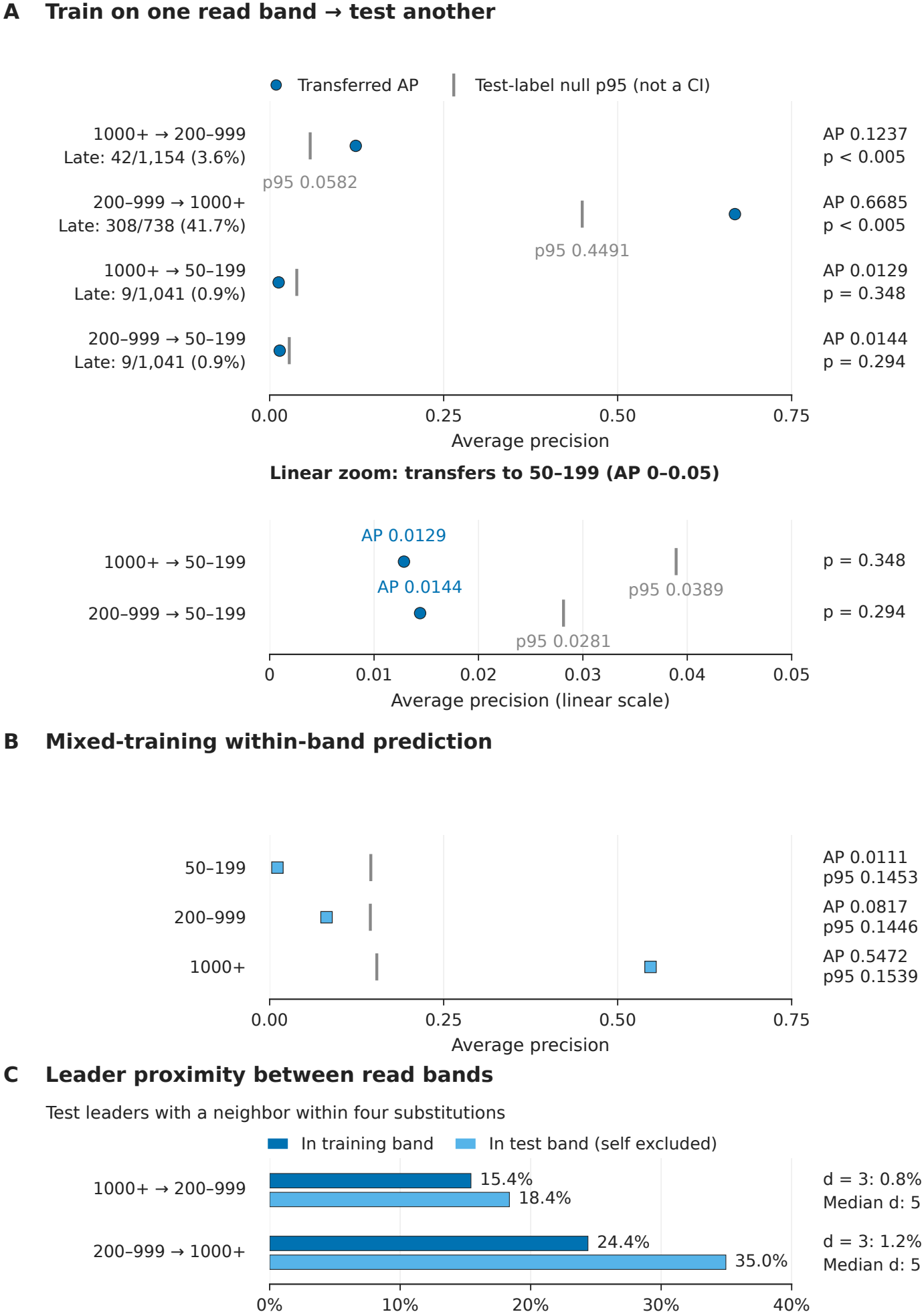
Transfer within the original selection. **A,** Training-band *→* test-band APs against fixed-score test-label shuffled thresholds (200 shuffles); the zoom repeats the unsupported lowest-band results (p = 0.348 and 0.294; 9 later families among 1,041). **B,** Mixed-band training provides separate held-out context, using full-label refitting thresholds. **C,** Nearest-leader proximity within and between the two higher read bands. Distinct two-substitution families have leader distance at least three by construction. These are descriptive distances, not exclusion tests. AP denotes average precision; bands use reads at the maximum-share round. The two ranking evaluations differ in training population and null convention and are not a paired superiority test; threshold ticks are not confidence intervals.

## 5 Does the timing-associated structure transfer between selections?

A signature learned within one selection could reflect that campaign’s sampled sequences. We therefore tested whether timing prediction, a fixed fitted score and prominent motif directions extended to an independently conducted C5 selection. Three datasets distinguish this test from a sequencing-depth comparison:

- **Original C5 series:** the seven-round selection used in §§3–4.
- **C5 resequencing:** deeper sequencing of the same physical samples from the original C5 series. This is a sequencing-depth comparison, not another selection.
- **Independent C5 replicate:** a second seven-round selection against C5, using the same library design but a different oligo input pool.

With highly diverse input libraries sampled in separate campaigns, recurrence of predictive structure need not require identical winning sequences or the same best-performing model.

### 5.1 Distinguishing resequencing from a second selection

The original and independent selections used the same library design but different oligo input pools. Comparing input-pool peptides observed with at least six reads gave subsets of 9,803 and 9,121 peptides, with none shared. This describes the sequenced subsets, not complete physical-library disjointness.

Resequencing closely reproduced the original series: 2,918 matched eligible families had 99.4% timing-label agreement. It therefore provides a sequencing-depth check, whereas the second physical selection tests transfer to a separately sampled campaign. Detailed sequence and timing correspondence is in Supplementary Table S3.

### 5.2 Prediction recurs, but the best representation changes

Using the same family construction and screening-aware comparison, the independent replicate’s maximum AP was **0.2393**, above its shuffled threshold of **0.1204** (p < 0.005; Table 3). A frozen ESM-2 representation supplied this maximum, rather than the position-specific model selected in the original series. The original configuration still gave detectable prediction in the replicate, at AP **0.1742** against its individual threshold of **0.1142** (p < 0.005).

**Table 3:** Timing prediction across the three C5 datasets. The maximum and its shuffled reference cover the same 31 configurations at the designated seed. The selected model is the original series’ trimer logistic configuration, shown beside its individual-model reference. Family counts are eligible families with later-peaking families in parentheses; null denotes the shuffled p95 threshold.

| **series** | **families (late)** | **max AP** | **max null** | **p** | **selected AP** | **selected null** |
|---|---|---|---|---|---|---|
| original series | 2,933 (359) | 0.2526 | 0.1450 | < 0.005 | 0.2526 | 0.1377 |
| resequencing | 3,180 (353) | 0.2515 | 0.1337 | < 0.005 | 0.2403 | 0.1249 |
| ind. replicate | 2,961 (293) | 0.2393 | 0.1204 | < 0.005 | 0.1742 | 0.1142 |

Thus, timing predictability recurred without an identical model ranking. Seven of ten ESM-2 configurations exceeded the best short-pattern configuration in the independent replicate, and the leading ESM-2 versus trimer difference persisted across all cross-validation repeats. This is a useful distinction: replication supports sequence-associated timing structure, while representation choice remains dependent on the sampled selection.

### 5.3 A fixed model ranks families in another selection

To test transfer directly, we fitted the selected configuration on all eligible families in one series and applied it unchanged to another. All three evaluated directions exceeded their fixed-score test-label shuffled references (p < 0.005; Table 4, Figure 6). Training on the original series yielded AP **0.2281** in the independent replicate; training on resequencing and testing on the independent replicate gave **0.2295**, and the reverse direction gave **0.2989**.

**Figure 6:**
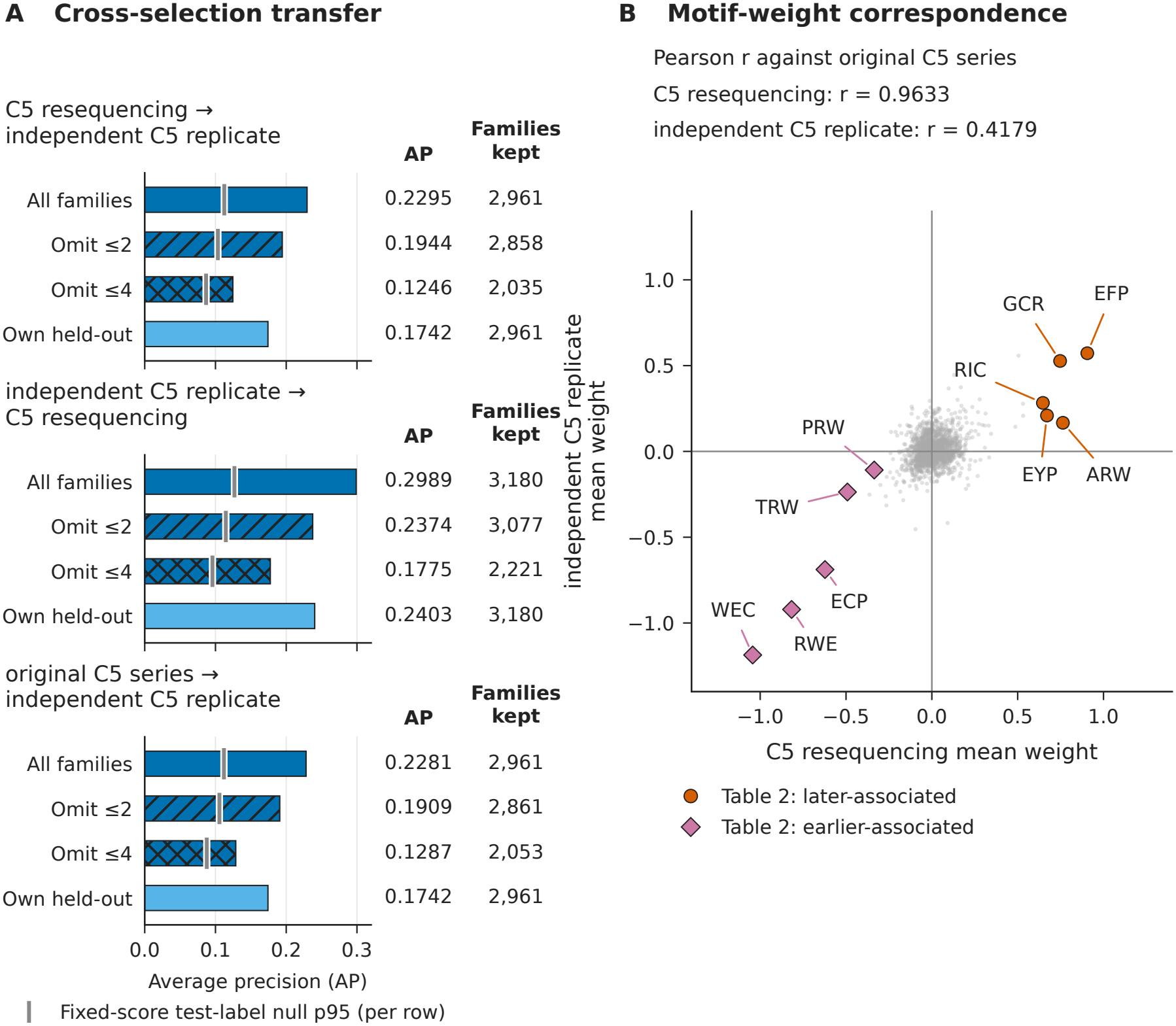
Transfer and motif recurrence. **A,** Three cross-selection rankings, with and without exclusions within two or four substitutions of any training leader, against variant-specific test-label shuffled references (all nine p < 0.005). Within-series held-out AP is separate context, not a paired test. **B,** Position-summed mean weights for all 8,000 motifs in C5 resequencing (x) and the independent replicate (y), averaged across cross-validation fits; the ten Table-2 motifs are labeled and retain their signs in both datasets. The annotated Pearson correlations, 0.9633 and 0.4179, compare each dataset with the original series, not with each other or the plotted axes. Leading motif directions recur despite substantial changes in the full weight ranking. AP denotes average precision; null ticks are thresholds, not confidence intervals.

**Table 4:** Cross-selection transfer. Each direction fits on all eligible training families and ranks the test series with fixed scores. Exclusions remove test leaders within the stated distance of any training leader. Every variant has its own test-label shuffled reference; count-reference context is in Supplementary Table S5. Exclude *≤*k removes test leaders within k substitutions of any training leader; null denotes the test-label shuffled p95 threshold.

| **training → test** | **test families** | **AP** | **null** | **p** |
|---|---|---|---|---|
| resequencing → ind. replicate | 2,961 | 0.2295 | 0.1124 | < 0.005 |
| — exclude ≤2 | 2,858 | 0.1944 | 0.1034 | < 0.005 |
| — exclude ≤4 | 2,035 | 0.1246 | 0.0867 | < 0.005 |
| ind. replicate → resequencing | 3,180 | 0.2989 | 0.1268 | < 0.005 |
| — exclude ≤2 | 3,077 | 0.2374 | 0.1146 | < 0.005 |
| — exclude ≤4 | 2,221 | 0.1775 | 0.0957 | < 0.005 |
| original series → ind. replicate | 2,961 | 0.2281 | 0.1120 | < 0.005 |
| — exclude ≤2 | 2,861 | 0.1909 | 0.1056 | < 0.005 |
| — exclude ≤4 | 2,053 | 0.1287 | 0.0877 | < 0.005 |

To test whether transfer extended beyond close sequence matches, we excluded test leaders within two or four substitutions of any training leader. Ranking remained detectable in every evaluated direction, including after the four-substitution exclusion (Table 4). The transferred signal therefore extends beyond the removed close matches. Transfer and within-series cross-validation use different training populations and are not a paired superiority comparison.

### 5.4 Leading motif directions recur

All ten leading motifs in Table 2 kept their sign in the independent replicate. WEC, RWE and ECP remained its three strongest earlier-associated motifs, while EFP and GCR remained among its strongest later-associated motifs. The strongest placements of GCR, WEC and ECP also recurred at residues 3–5, 4–6 and 5–7. These results extend the interpretation beyond the original fit (Supplementary Table S2).

The full weight ranking was less stable: Pearson correlation with the original series was 0.4179 for the independent replicate, compared with 0.9633 for resequencing. Nor was the original positional advantage over composition or position-free counts established in the independent replicate (Supplementary Table S4). Only the highest read band exceeded its shuffled reference in all three datasets (Supplementary Table S5). Replication therefore supports timing detection, transferred rankings and prominent motif directions, not identical performance across representations or read bands.

The fitted score therefore transferred between independently sampled C5 campaigns, and prominent motif directions recurred despite changes in the most effective representation. This transfer concerns ranking by later-peak tendency, not binding.

### 5.5 Mining peak-timing signatures in MET selections

We applied the same workflow to E14 and E12, two independently sampled libraries from a published RaPID selection against MET [6]. The C5 cutoff (rounds 1–2 versus 3–7) left only five early-peaking families in E14 and none in E12, so it could not be evaluated with the same procedure. Recovery increased at round 4 in both libraries, so we compared peaks in rounds 1–3 with peaks in rounds 4–7. The highest held-out AP exceeded the shuffled threshold in both libraries: 0.6931 versus 0.6643 in E14 (p = 0.0050) and 0.4991 versus 0.4518 in E12 (p = 0.0199). Simple positional scores ranked first in both libraries.

To interpret the timing signal, we inspected the trimer weights. In E14, YDS and FDS starting at residue 7 and DSK starting at residue 8 had positive weights for later peaks (counting the initiator). These overlapping features recover the (Y/F)DSK core at residues 7–10 of MET-binding family F–II in Zhao et al. [6] (their Table 2). In E14, 32 of 41 families whose representative carried this core peaked later, compared with 299 of 516 other families. The same direction was visible in the lowest peak-read band (18 of 27 versus 174 of 387). In E12, 3 of 4 carriers peaked later versus 34 of 125 other families, but three of the four carriers were in the highest peak-read band (Supplementary Methods).

The positional trimer model trained in one MET library ranked families in the other above its shuffled threshold in both directions, including after excluding test leaders within four substitutions of a training leader (Table 5). In pilot sensitivity checks on the same data, E14 *→* E12 transfer after the four-substitution exclusion did not exceed the shuffled threshold when the evaluation accounted for peak-read bands or when all assigned peptide reads were used for normalization.

**Table 5:** Transfer between MET libraries. The trimer model is fitted in the training library and applied unchanged to the test library. Exclude *≤*k removes test leaders within k substitutions of any training leader; null denotes the 95th percentile of the test-label shuffled reference.

| **training → test** | **test families** | **AP** | **null** | **p** |
|---|---|---|---|---|
| E14 → E12 | 129 | 0.4043 | 0.3897 | 0.0249 |
| — exclude ≤2 | 122 | 0.4119 | 0.3752 | 0.0199 |
| — exclude ≤4 | 119 | 0.3678 | 0.3495 | 0.0249 |
| E12 → E14 | 557 | 0.6398 | 0.6325 | 0.0199 |
| — exclude ≤2 | 550 | 0.6675 | 0.6347 | 0.0050 |
| — exclude ≤4 | 546 | 0.6594 | 0.6363 | 0.0149 |

## 6 Does the timing score relate to peptide affinity?

Returning to C5, final-round abundance tells where a candidate ended up, while peak timing tells when its family reached its largest share of the pool. We asked whether the timing score and final-round abundance each relate to SPR-measured apparent affinity in the same nominated peptides, which were chosen without a timing-score rule.

Candidates were nominated manually after sequencing and before SPR results were known, using final-round abundance, clustering and expert judgment rather than a timing-score rule, synthesized by solid-phase peptide synthesis (SPPS), and cyclized with DBX chemistry to match the display setup. Of 22 reported candidate assays, 13 peptides from 12 families met the affinity-endpoint criteria: a finite positive reported dissociation constant KD without an estimated or out-of-range qualification, and provider-reported occupancy at the highest tested concentration of at least 20%. These pilot eligibility criteria are detailed in Supplementary Methods and do not constitute comprehensive fit validation.

We express apparent affinity as pKD = *−*log10(KD in M), so higher values indicate stronger affinity. A fixed timing model fitted to all eligible original-series training families scored each exact peptide sequence. Its output was the timing score defined in §2.2; no SPR outcome was used in fitting, although the tested families were included in timing training. Both scores were compared with the same affinity endpoint in the same 13 peptides.

Across the 13 peptides, timing score and log10 individual-sequence round-7 reads had positive observed correlations with pKD: Spearman rho **0.390 and 0.473**, respectively (Figure 7). The two scores showed little observed rank association (*−***0.038**), yielding different rankings in this panel. Together, these observations motivate testing timing scores alongside abundance, rather than treating them as interchangeable rankings; they do not establish comparable predictive utility or added selection benefit.

**Figure 7:**
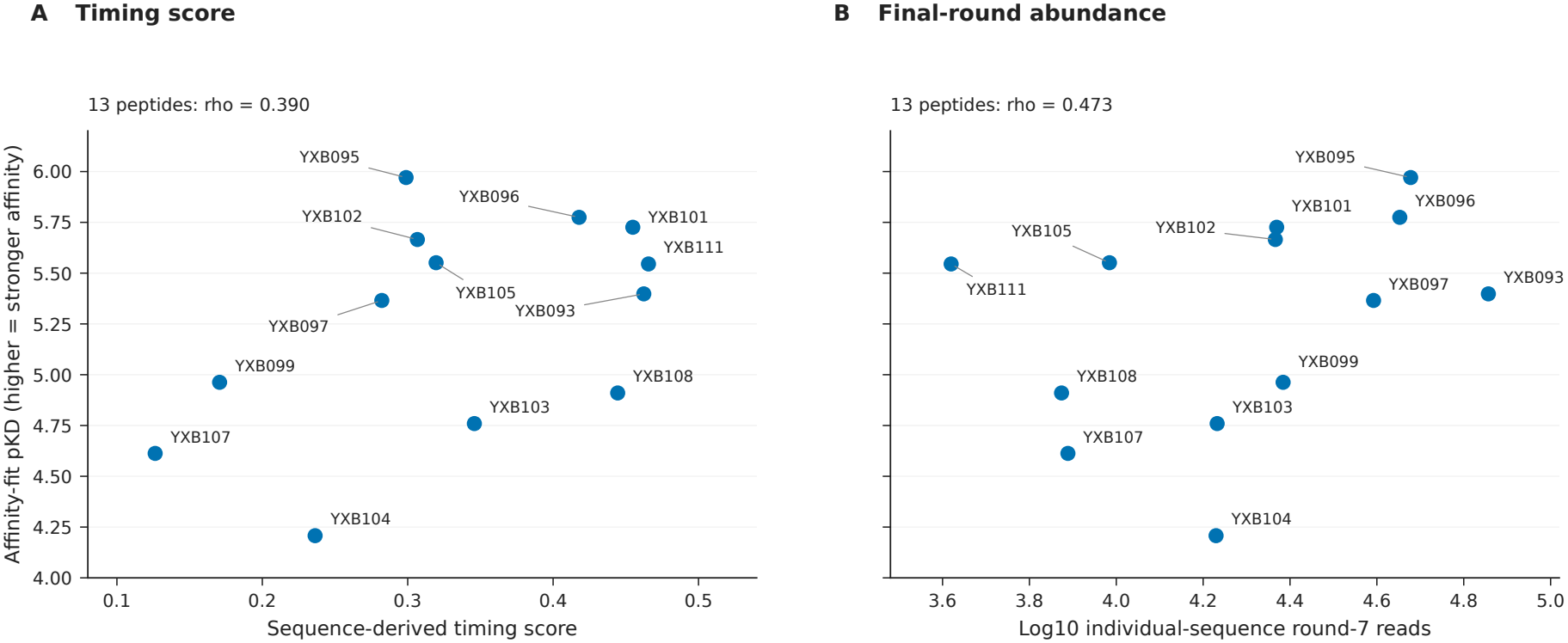
Different timing and abundance rankings alongside peptide affinity. **A,** Timing score versus affinity-fit pKD, where pKD = *−*log10(KD in M) and higher values indicate stronger apparent affinity. **B,** Individual-sequence round-7 abundance versus the same pKD values. Both panels show the same 13 eligible, manually nominated peptides. Annotations are descriptive Spearman correlations with pKD; timing–abundance rho is *−*0.038. The panel contains 12 families, with YXB103/YXB105 sharing family 502. The timing model used no SPR outcomes but included the tested families in timing training. Apparent-affinity associations do not establish added candidate-selection benefit. Methods, measurement qualifications, sensitivity analyses and exploratory bootstrap intervals are described in Supplementary Methods; Table S6 lists the eligible peptides and their reported values, and Table S7 summarizes the descriptive correlations.

As a sensitivity check, we excluded measurements with provider-reported top-concentration occupancy above 100%; this is a flag-based convention, not an established assay-failure rule. The full-panel timing association remained positive. In a descriptive lower-abundance subset, timing also correlated positively with affinity; its correlation was numerically larger than abundance’s, but that ordering was sensitive to family omissions (Supplementary Methods) and reversed under this occupancy check (Supplementary Table S7). The inferential limit is that these correlations describe peptides already nominated for testing, conditional on nomination and endpoint availability; they neither establish a general affinity relationship nor test whether using the score would improve nomination. The exploratory family-bootstrap intervals are wide and span zero, and fit-residual QC was unavailable. The separate KD estimates reported from fitting binding kinetics did not show the same positive overall timing association. Supplementary Methods describe assay accounting, eligibility and subset definitions, measurement qualifications, family-omission analyses and bootstrap intervals; Table S6 lists the eligible peptides and their reported values, and Table S7 summarizes correlations by population and endpoint.

## 7 Discussion

Peptide sequence captures a reproducible component of selection history. In the original C5 campaign, short patterns and their positions improved timing prediction beyond amino-acid composition, and removing larger motif sets affected ranking more than removing the leading motif alone. The fitted score transferred to an independently sampled C5 campaign, including after excluding close sequence matches, while prominent motif directions recurred. The central result is therefore a transferable sequence–timing relationship, not an identical model ranking in every selection.

Counts already reveal when a measured family peaked; sequence prediction instead characterizes the sequence information associated with that history and tests its transfer. Overlap among the most abundant final-round peptides is a separate result: resequencing preserved all ten highest-abundance peptides, whereas the independent selection shared only four of its top ten with resequencing (Supplementary Table S3), despite detectable timing-score transfer. Thus, recurring sequence-associated structure need not require identical final-round winners. The positioned cysteine-containing motifs also connect the statistical description to known library designs, without assigning a binding or cyclization mechanism.

EasyDIVER+ quantifies observed enrichment [4], while Chen and colleagues characterize selection dynamics and sequence-space organization across multiple experimental systems [5]. Our contribution is evidence that a defined aspect of selection history—early versus later peak timing—has sequence-associated structure detectable under related-variant-separated evaluation and transferable between independently sampled C5 campaigns. Representation comparisons identify the sequence detail supporting that relationship. The distinction is the evaluated predictive relationship, not the ability to calculate enrichment or visualize sequence patterns. Prior studies used sequencing data from display selections to guide candidate discovery [7–9]. Here the SPR comparison was exploratory: it asked whether a score trained on peak timing also relates to apparent affinity.

In the nominated SPR panel, the timing score and final-round abundance gave different rankings, and each showed a positive descriptive association with apparent affinity. The different rankings raise a practical possibility: the timing score might help identify binders that the usual nomination workflow would otherwise miss. We are now applying this signature-mining procedure to new internal mRNA-display campaigns, comparing nomination with and without the timing ranking mined from each campaign, with candidate lists fixed before SPR results are known. Benefit can be judged by an outcome such as the proportion of nominees confirmed as binders—whether the score improves binder yield, not merely whether the lists change.

Together, these results identify recognizable sequence-associated structure in mRNA-display selection history. The timing relationship transferred between two independently sampled selections against C5 that used the same library design. In the published MET selections, the same workflow recovered a later-peak signature that overlapped the consensus of a reported MET-binding family. This illustrates how timing analysis can recover sequence features that are interpretable in the context of a different selection system.

## Data and code availability

The data and analysis code supporting this study are available from the corresponding author on reasonable request.

## Supplementary material

The supplementary material provides detailed construction, evaluation and interpretation methods, including the MET analysis; the original seven-component assessment (Table S1); replicate comparisons (Tables S2–S5 and Figure S1); eligible SPR peptides and descriptive affinity associations (Tables S6–S7); and family size, peak timing, and transfer between read bands (Tables S8–S9). Supplementary Note S1 explains the pilot prediction-assignment defect and its correction.

## Declarations

### Author contributions

Ye Yuan: Conceptualization, Methodology, Software, Validation, Data curation, Writing – original draft, Writing – review & editing, Visualization. Yangbo Xiao: Conceptualization, Methodology, Validation, Data curation, Writing – original draft, Writing – review & editing. Zhe Li: Software, Validation, Data curation, Writing – review & editing, Visualization. Kaiqiang Hu: Writing – review & editing, Supervision, Project administration, Funding acquisition. Pengfei Gao: Supervision, Project administration, Funding acquisition. Pengwei Pan: Supervision, Project administration, Funding acquisition. Fang He: Supervision, Project administration, Funding acquisition.

### Ethics and approvals

Not applicable. This study did not involve human or animal subjects.

## Acknowledgments.

We thank our colleagues in the Peptide Platform Team, Generative Biology, and Biologics Group of Pharmaron In Vitro Biology (IVB) for their input and advice. We thank our colleagues in the Biophysics Group of IVB for their rigorous SPR work.

