## Supplementary material for "Identifying sequence signatures predictive of mRNA display enrichment timing"

**Peptide Discovery**
`Modeling mRNA display`

### Identifying sequence signatures predictive of mRNA display enrichment timing


Ye Yuan[1,2,†,*], Yangbo Xiao[2,†], Zhe Li[1,2], Kaiqiang Hu[1,2,*], Pengfei Gao[2], Pengwei Pan[2], and Fang He[2]

[1] Generative Biology, Pharmaron Beijing Co., Ltd.
[2] In Vitro Biology, Pharmaron Beijing Co., Ltd.
[†] These authors contributed equally. [*] Co-corresponding authors

Correspondence: kaiqiang.hu@pharmaron.com

### Supplementary material

#### Contents



- Supplementary Methods ... 3
  - construction and evaluation details ... 3
  - parameter choices and sensitivity comparisons ... 5
  - the 32 evaluated model configurations ... 6
  - the independent-replicate evaluation ... 7
  - the prespecified seven-component assessment ... 8
  - exploratory peptide-affinity assessment ... 9
  - the MET evaluation ... 11
- Supplementary Notes ... 11
  - Note S1. The pilot prediction-assignment defect ... 11
- Supplementary Tables ... 12
  - Table S1. Prespecified components and outcomes ... 12
  - Table S2. Motif weights across the three C5 datasets ... 12
  - Table S3. Family and peptide correspondence across C5 datasets ... 13
  - Table S4. Sequence-representation comparisons across C5 datasets ... 14
  - Table S5. Read-support performance and overall ranking/reference context ... 14
  - Table S6. Eligible peptides and lower-subset membership ... 15
  - Table S7. Descriptive SPR correlations by subset and endpoint ... 16
  - Table S8. Family size and peak timing in the original C5 series ... 17
  - Table S9. Transfer between read bands in the original C5 series ... 17
- Supplementary Figures ... 17
  - Figure S1. Read-support limitations and representation increments ... 18

### Supplementary Methods

#### construction and evaluation details

##### Family representatives and separation

Counts are peptide-assigned totals in processed amplicon tables rather than raw sequencing-read totals. The common round denominator includes all eligible 15-residue, stop-free sequences, including below-six-read and unresolved-amino-acid sequences excluded from family construction. It remains fixed after family eligibility filtering. A family’s representative is the member with the most reads in the maximum-share round; ties are resolved by the first member in the fixed input order, which sorts sequences by their numerical amino-acid encoding.

Five-fold family-separated evaluation is repeated five times. Within each repeat, families are shuffled separately by timing class and distributed cyclically among folds. This yields 25 fits and five held-out predictions per family; repeats assess partition sensitivity, not independent experimental replication. No pair within two substitutions can cross training and testing under the connected-family construction.

Stricter separation links existing families through leaders at distances of three or four substitutions. Each connected leader group stays within one fold; the two-substitution families and timing labels are unchanged. Group allocation uses the majority timing label, early for ties, with whole-group shuffling and cyclic allocation. Both classes are checked on both sides of each split.

The subfamily comparison instead links members within one substitution. Each subfamily inherits its parent’s label and eligibility, but has its own representative: the member with the highest count in any round, with literal amino-acid alphabetic ordering for ties. Subfamilies from the same parent family can appear on opposite sides of training/test splits. This changes prediction units and representatives as well as separation, so its AP difference is not an isolated estimate of leakage. The six compared logistic configurations use k = 2 or 3 and C = 0.01, 0.1 or 1.0. Their mean APs were 0.32–0.41, compared with 0.23–0.25 under family separation; the selected configuration gave 0.3918 versus 0.2526.

At sequence-family radii 1–5, the constructed counts were 136,203 / 136,121 / 135,854 / 134,488 / 125,598. Those counts are a construction assessment; labels and prediction were not re-derived at every radius. Leader-based separation at three and four substitutions gave APs of 0.2483 and 0.2257. At a five-substitution leader-linking distance, one connected group would contain 733 of the 2,933 prediction families.

##### AP, references and count replay

AP summarizes the precision–recall ranking of later-peaking families. Equal scores enter together; with precision P_j and recall R_j after each score group,

$$\mathrm{AP} = \sum_{j} (R_j - R_{j-1}) P_j, \qquad R_0 = 0.$$

Overall AP is calculated separately within each complete held-out repeat and averaged across five repeats. Read-band AP pools held-out rows across repeats. The main configuration selection uses seed-averaged AP, whereas the screening-aware observed and shuffled maxima use the first designated fitting seed and the same 31 contenders. Full-label permutation preserves the overall later-class fraction, not fractions within read bands. Transfer tests instead hold scores fixed and shuffle test labels within the particular test population.

The family-total-read reference is $\sum_t c(f,t)$. Commonness references use training-leader pattern frequencies without labels or read weighting. For pattern w of length k, the add-one-smoothed frequency is $(n_w + 1)/(n + 20^k)$, where $n_w$ is its occurrence count and n the total number of pattern occurrences. Repeated occurrences count separately. A leader’s commonness score is the mean natural-log frequency across its patterns, recomputed within each training split. It is not a measure of starting-library abundance.

For commonness-matched evaluation, each family contributes one held-out prediction/commonness pair per repeat. Pooled rows are sorted into ten approximately equal-size rank groups; tied commonness is resolved by repeat-then-family order and can span boundaries. AP is calculated within groups and averaged using row-count weights, omitting groups without a later row and renormalizing. Groups stay fixed under shuffles. The analogous within-read-band comparison also uses pooled rows and row weights. Dimer and trimer reference APs were 0.1222 and 0.1361, against individual thresholds of 0.1364 and 0.1358; the latter reference therefore has a small association of its own.

The illustrative 25%-training-precision operating point chooses the threshold maximizing training recall while maintaining that precision, with larger thresholds resolving ties. Each threshold is applied unchanged to held-out families. Mean held-out later recall was about 70% over folds where the training target was attainable; this does not summarize achieved held-out precision or binding recovery.

Count replay independently samples each round’s family count from a Poisson distribution with its observed count as mean. The round denominators and eligible set stay fixed, and timing labels are recomputed in 100 simulations. Mean binary agreement was 0.992 and retention of originally later labels about 0.971. These are conditional label-stability statistics, not a classifier-recall ceiling or an assessment of systematic sequence-correlated bias. Family-total-read reference APs in the 1000+ / 200–999 / 50–199 bands were 0.902 / 0.307 / 0.035.

#### Interpretation, uncertainty and verification

The selected trimer model’s coefficients are summarized over 25 fits at each position and after position summation within each fit. Motifs for removal are ordered by absolute mean position-summed weight, with amino-acid-code tie ordering. One list from all full-model fits is reused across reduced-model splits. Removal deletes all 12 indicators of each motif; the combined model has 20 composition fractions and 1,200 indicators for the selected top 100 motifs. This is a retrospective, label-informed feature choice.

Fifteen reduced-input/removal configurations were evaluated with 200 shared label shuffles; all exceeded their individual references. Removing the top 1, 5, 20 and 100 motifs cost 0.0002, 0.0084, 0.0366 and 0.0727 AP. The full-minus-composition observed difference is 0.0613, distinct from the paired-bootstrap mean of 0.0618. Bootstrap comparisons sample families with replacement, carrying all repeat/model predictions together, calculate AP differences by repeat, then average. The 95% interval uses percentile bounds from 2,000 shared resamples; the one-sided p-value is the add-one fraction of valid differences at or below zero. Draws without later families are omitted and counted.

Motif stability uses Jaccard overlap, the intersection divided by the union of two top-20 sets. Mean overlap across fit pairs was 0.538 for largest weights, 0.514 for smallest weights and 0.637 for largest absolute weights. Mean pairwise Pearson correlation over all 8,000 position-summed weights was 0.859. Eighteen of the top 20 trimers contained a dimer from that model’s direction-matched top-20 list. These are within-series fit-stability measures, separate from cross-selection recurrence.

Refitting the full dimer and trimer models with identical inputs, cross-validation groups, and optimizer settings reproduced all 14,665 held-out prediction rows byte-for-byte for each model. Predictions from the selected model were also identical across ten fitting seeds. These are computational reproducibility checks on the corrected full models, not independent experimental replication. Note S1 describes the pilot prediction-assignment defect and its correction; the contaminated pilot estimates do not validate the corrected results.

#### parameter choices and sensitivity comparisons

The workflow distinguishes sequence inclusion before family construction, family inclusion for prediction, and training/test separation. These are different operations; varying one does not constitute a sensitivity test of the others.

| choice | purpose | evaluation scope |
| --- | --- | --- |
| Standard-amino-acid 15-mers with at least six reads in one round | Exclude the least-supported sequence identities before grouping | Fixed construction setting; family construction was not repeated at other sequence-read thresholds. |
| Two-substitution connected families | Combine nearby variants and prevent their separation across training/test folds | Family counts recorded at radii 1–5; prediction tested with stricter leader-linked separation at three and four substitutions. Labels and prediction were not re-derived for every construction radius. |
| Early peaks in rounds 1–2 versus later peaks in rounds 3–7 | Form a populated binary timing task rather than seven separate peak-round classes | Compared with alternative label schemes for class balance, count-replay stability and holdout feasibility. The round-2 boundary was not varied in the prediction comparison. |
| At least 50 reads at the maximum-share round for prediction | Restrict the primary task to better-supported family trajectories | Prediction and label composition also evaluated at a 10-read filter; comparison below. |
| Read bands 50–199, 200–999 and 1000+ | Examine whether ranking information differs by read support | Fixed descriptive bands, not optimized boundaries. Within-band prediction and transfer are reported in the main text. |
| Five-fold cross-validation repeated five times | Evaluate families excluded from fitting under several partitions | Five different family-to-fold assignments, 25 fits; repeats are not independent experimental replicates. |

| choice | purpose | evaluation scope |
| --- | --- | --- |
| 200 shared label shuffles | Assess ranking against broken sequence–label associations under a fixed evaluation budget | Add-one p-value resolution and minimum are $1/201 \approx 0.005$. |

**Timing-label assessment.** At the 50-read family filter, the seven individual peak-round classes contain 1, 2,573, 283, 57, 11, 3 and 5 families in rounds 1–7. Several cannot populate both sides of a cross-validation split. The early/later partition gives 2,574 early and 359 late families. The label-definition analysis assessed this binary alongside alternative descriptions of onset, share retention and changes between rounds using class balance, count replay and holdout feasibility. That assessment motivated the operational timing label; it did not validate a universal early/late boundary or demonstrate invariant model performance across alternative labels.

**Prediction-read-filter comparison.** Both rows below use the same position-specific trimer logistic model with $C = 0.1$, with separate cross-validation fits on each eligible set. AP is the mean over five held-out repeat rankings at the designated fitting seed. The null percentile and p-value are the individual configuration’s 200-refit label-shuffle results, not the model-screening-aware maximum.

| family count at maximum-share round | families | late | late fraction | AP | individual-model null p95 | p |
| --- | --- | --- | --- | --- | --- | --- |
| $\geq$50 reads | 2,933 | 359 | 12.2% | 0.2526 | 0.1377 | 0.005 |
| $\geq$10 reads | 14,178 | 686 | 4.8% | 0.1658 | 0.0528 | 0.005 |

The model exceeds its individual shuffled reference in both sets. Their APs are not estimates on the same test population: the lower filter admits additional low-count families and changes the class fraction. The comparison does not vary the six-read sequence threshold, the family radius or the early/late boundary. When position 1 is omitted in the 10-read analysis, two leaders begin with isoleucine rather than methionine; the identical position-dropping rule still applies.

#### the 32 evaluated model configurations

The comparison spans six model families. A configuration is one setting combination within a row below; the counts sum to 32. All model inputs are sequence-based, with position 1 omitted. The original family labels and cross-validation partitions are shared across configurations. The main selection uses seed-averaged overall AP at the 50-read filter, with lower seed variation and then lower empirical p-value as tie breakers. The selection-aware permutation statistic instead uses the designated seed for the same observed and shuffled calculations, as described in main-text §2.3. The chosen $k = 3$, $C = 0.1$ logistic model supplies both the selected configuration and that statistic’s observed maximum.

| model family | configurations | input and varying settings |
| --- | --- | --- |
| Classical sequence scores | 3 | Positional background log-likelihood; positional late/early log-odds; position-free trimer Bernoulli naive Bayes. All use add-one smoothing and a training-fitted one-parameter sigmoid score transform. |
| Residue/composition logistic regression | 4 | 280 positional residue indicators plus 20 composition fractions; L2 penalty $\lambda = 0.01$, 0.1, 1 or 10 on mean log loss. |
| Position-specific k-mer logistic regression | 6 | k = 2 or 3 $\times$ inverse L2 strength C = 0.01, 0.1 or 1. |
| Gradient-boosted trees | 5 | Composition plus position-free k-mer counts: k = 2 with learning rate 0.05 or 0.1 $\times$ 15 or 31 maximum leaves; k = 3 with learning rate 0.1 and 31 leaves. |
| Multilayer perceptrons | 4 | Positional residue indicators; hidden widths 64/32, 128/64 or 32/16 with weight decay 0.0001, plus 64/32 with weight decay 0.001. |
| Frozen protein-language-model representations plus logistic regression | 10 | ESM-2 6-layer/8-million-parameter representations at layers 1, 3 or 6 with residue-mean pooling, or layer 6’s classification-token representation; 12-layer/35-million-parameter model at layer 12 with residue-mean pooling. Each of these five representations uses C = 0.1 or 1. |

**Fixed fitting conventions.** Classical scores transform raw scores with a sigmoid centered at the training median, fitting only its slope against the training labels (100-step cap, gradient tolerance $10^{-10}$). The residue/composition logistic model uses damped Newton iterations (100-step cap, gradient tolerance $10^{-8}$, unpenalized intercept). The position-specific logistic models use lbfgs, a 1,000-iteration cap and tolerance $10^{-6}$. Gradient boosting uses 100 iterations, minimum leaf size 20, 16 histogram bins, no L2 penalty and no early stopping. Neural networks use ReLU hidden layers, Adam, learning rate 0.001, 100 epochs, batch size 128 and a training-derived late-class loss weight equal to the early/late count ratio. Protein-language-model representations are frozen, not fine-tuned; their logistic classifiers use lbfgs, a 1,000-iteration cap and tolerance $10^{-4}$. Classifier seed variation was assessed with ten fitting seeds per configuration.

The composition-plus-trimer gradient-boosted configuration is included in the 32-configuration comparison but is excluded from both the observed and shuffled maxima of the 31-configuration selection-aware statistic. The prespecified-assessment section below explains the exclusion.

#### the independent-replicate evaluation

The three C5 datasets serve different purposes. Reanalysis of the original C5 series is a computational reproducibility check, not independent experimental replication. C5 resequencing sequences the same physical samples more deeply and checks sensitivity to sequencing depth; it is not a second selection. The independent C5 replicate tests transfer to a separate selection using the same library design but a different oligo input pool. The shared design and experimental relationship are taken from the study documentation; vendor sample labels alone do not establish independence, and the non-overlapping observed input-pool subsets (at least six reads) do not establish complete physical-library disjointness. All three datasets use the original-series construction and eligibility settings: 15-residue standard-amino-acid pool sequences with at least six reads in some round; families as connected groups at Hamming distance at most 2; the peak round as the largest share with earlier-round ties; the timing label early (rounds 1–2) versus late (3–7); the prediction filter of at least 50 reads at the maximum-share round; and the read bands of main-text §2.2. As a computational check, reconstruction of the original C5 series was required to reproduce the original timing-label analysis exactly: 146,145 pool peptides, 136,121 families, 2,933 families meeting the 50-read prediction criterion, and 359 later-peaking families among those eligible, as well as the family peak-round distribution, per-round pool reads, and round denominators.

The selection-aware comparison of main-text §2.3 used the same fixed 31 of the 32 configurations in each dataset: at the designated fitting seed, the observed maximum was compared with the 95th percentile of the maxima from 200 shared label permutations. The excluded configuration was not fitted in this analysis. Reusing the original analysis’s split and permutation seeds reproduced the original-series shuffled threshold and all 200 shuffled maxima exactly. Fitting-seed sensitivity was assessed with ten seeds on the selected configuration in each series; the AP is identical across seeds in all three.

Cross-selection transfer (main-text §5.3) fits the selected configuration to all training-series families that meet the 50-read prediction criterion and applies the fitted predicted late probabilities to every test-series family that meets the same criterion. The null holds the scores fixed and permutes the test series’ labels (the §2.3 transfer convention), 200 permutations per direction, with the abundance reference sharing each direction’s permutation stream. Near-duplicate structure is measured as each test family’s minimum Hamming distance to any eligible training-series leader; the exclusion variants remove test families at distance at most 2 or 4, each with its own fixed-score permutation null.

For the motif-weight comparison (main-text §5.4), the selected configuration was fitted 25 times by cross-validation in each series, and its mean position-summed weights were compared with the original-series weights using Pearson and Spearman correlations over all 8,000 trimer weights, sign agreement of the ten main-text Table-2 motifs, and the strongest signed placements of the three §4.2 position-level examples. For the sequence-representation comparison (main-text §5.4), the paired family bootstrap of §2.5 compares the position-specific trimer model with the composition-only and position-free trimer models within each series, using 2,000 shared family resamples, per-repeat AP differences averaged over repeats, percentile 95% intervals and add-one one-sided p-values.

Dataset correspondence (main-text §5.1) matches prediction-eligible families by identical 15-residue leader sequence and pool peptides by sequence identity; a peptide’s peak is its maximum-count round with earlier-round ties, and the well-supported subset requires at least 50 reads on both sides. Input-pool overlap compares the $\geq$6-read subsets of the two input pools, with the top-1,000 sets ranked by reads. Final-round overlap compares the round-7 top-10 and top-100 peptides and family leaders, and the minimum Hamming distance from each of the 20 most abundant peptides to the 100 most abundant round-7 peptides in the other series.

#### the prespecified seven-component assessment

Before the final evaluation, we specified a seven-component assessment covering overall ranking, ranking in each of the three peak-round read bands, ranking within groups matched on either commonness score, and Brier skill relative to a constant predictor using the later-class fraction. Each measurement $m_i$ had a prespecified threshold $\tau_i$, with $J = 7$ components. The rule was

$$V = \text{pass} \quad \Longleftrightarrow \quad m_i > \tau_i \text{ for every } i = 1, \ldots, J.$$

AP thresholds were derived from label permutations. The overall threshold used the selection-aware maximum over the same 31 of the 32 configurations in the observed and shuffled evaluations. The excluded model was a gradient-boosted tree model using amino-acid composition and trimer counts. Each read-band or commonness-matched AP was compared with its corresponding shuffled reference. The main-text Methods distinguish these full-label permutations, which shuffle labels across all eligible families and refit the models, from the transfer tests, which hold predicted late probabilities fixed and shuffle labels only within the test band. The transfer tests did not replace the prespecified read-band thresholds.

The gradient-boosted model’s exclusion was specified before the corrected final evaluation. Its rationale cited a pilot permutation p-value of 0.995; the pilot prediction-assignment defect also contaminated that pilot’s permutation results (Note S1), so the p-value is reported only to explain the exclusion and is not valid significance or negative-control evidence. The corrected selection-aware statistic accounts for screening among 31 configurations, not an unrestricted comparison of all 32.

Probability-prediction skill was assessed with Brier skill relative to a constant predictor at the analysis set’s late-class prevalence $\pi$. For N pooled family-by-repeat rows, a indexes a row, q_a is its predicted late probability and y_a is its observed binary timing label. These are distinct: q_a is a model output, whereas y_a records the observed early/late outcome. Neither is a statistical p-value; AP evaluates a ranking rather than an individual probability:

$$\mathrm{BS} = \frac{1}{N}\sum_a (q_a - y_a)^2, \qquad \mathrm{BS}_{\mathrm{const}} = \frac{1}{N}\sum_a (\pi - y_a)^2, \qquad \mathrm{BSS} = 1 - \frac{\mathrm{BS}}{\mathrm{BS}_{\mathrm{const}}}.$$

The Brier-skill threshold was BSS > 0, not a permutation percentile. This compares squared probability-prediction error with the constant predictor; it is not a separate demonstration of probability calibration. The assessment passed only if all seven components exceeded their thresholds. Component definitions, thresholds, and the requirement that all seven pass were unchanged after evaluation. Subsequent transfer results provide context but do not replace any component.

#### exploratory peptide-affinity assessment

##### Candidate nomination, synthesis and assay accounting

Candidates were nominated manually from the original C5 selection using final-round abundance, clustering and expert judgment, not a timing-score selection rule. Peptides were synthesized by SPPS and cyclized to match the display setup, as described in main-text §6. Candidate identities and the nomination-time individual round-7 counts were obtained from the nomination documentation and checked against the sequence-clustering results. Affinity-fit and kinetic-fit KD values, occupancy estimates and measurement qualifications were taken from the assay provider’s SPR report. Sequencing data were not used to infer peptide purity, cyclization yield or molecular speciation.

There were 22 reported candidate assays under the synthesis setup used in §6. Thirteen were eligible for the affinity analysis. Of the other nine, four had no reported affinity KD despite having a kinetic-fit KD (YXB090, YXB098, YXB100 and YXB106); four affinity values were qualified as estimated or out of range (YXB092, YXB109, YXB112 and YXB113); and one was reported to have no specific binding and no numerical KD (YXB094). Estimated values and absent affinity values were not filled using kinetic KD. Nonbinding was not assigned an arbitrary KD, and unreported nominees were not treated as nonbinders.

Main affinity eligibility required an exact sequence mapping, a finite positive reported affinity KD, finite top-concentration occupancy $\geq$20%, and no affinity-specific estimated or out-of-range qualification. References, nonspecific/nonbinding results and unavailable assays were excluded. Provider comments about excluded concentrations, proposed SCK repeats or complex 1:1 binding were treated as measurement qualifications rather than automatic exclusions from both endpoints. A sensitivity analysis that excluded assays on the basis of those comments did not change membership in the 13-peptide affinity panel and is not independent confirmation. The primary analysis included occupancy values above 100%; these flag measurements for sensitivity analysis but are not an established assay-failure criterion. The 20% minimum was an exploratory eligibility convention, not comprehensive fit validation.

##### Timing scores, abundance and nested subset

A single L2-regularized position-specific trimer logistic model (C = 0.1) was fitted to the timing labels of all eligible original-series families, using sequences with the initial residue omitted as in §2. Exact peptide sequences were scored without leader substitution or averaging cross-validation models. No SPR outcome was used in fitting. All tested families were nevertheless included in timing training; the results are not out-of-family affinity validation. YXB099, YXB103 and YXB105 were not the training-family leaders, and YXB103/YXB105 share family 502.

The abundance predictor is log10 individual-sequence round-7 reads, distinct from the family-total-read reference and peak-round read bands in the timing study. The lower-subset cutoff was the median log10 individual-sequence round-7 read count among 24 unique tested sequences across the two assay conditions, excluding the linear single-cysteine candidate and calculated before applying endpoint eligibility criteria. Peptides at or below the median cutoff (approximately **4.375 log10 reads**, or **23,734 reads**) were included. This rule was fixed for the descriptive follow-up, not prospectively preregistered; it was not searched for a favorable result or recomputed after exclusions or family omissions. Eight of the 13 eligible peptides meet this cutoff; they are a nested subset of the nominated panel, not a library-wide low-abundance sample or a replication dataset.

##### Descriptive associations, sensitivity, and measurement limitations

Correlations use average-tie Spearman ranks and pKD = −log10(KD in M). Every pairwise comparison uses the same endpoint-eligible rows. Table S7 summarizes descriptive correlations by population, assay condition and endpoint. The difference between two marginal correlations is not incremental predictive accuracy or conditional information. In the lower subset, whole families were omitted and remaining rows reranked without changing the cutoff. Across seven omissions the timing-minus-abundance difference ranges from −0.250 to +0.571: four positive, two negative and one zero. Timing’s own association remained positive across those omissions, but its relative advantage did not.

For the full 13-peptide affinity panel, the exploratory family-bootstrap 95% intervals are **−0.301 to +0.764** for timing–pKD (rho 0.390), **−0.050 to +0.837** for abundance–pKD (rho 0.473), and **−0.689 to +0.665** for timing–abundance (rho −0.038). The bootstrap used 2,000 draws of whole model families, carrying related peptides together. These broad intervals show the uncertainty of the observed associations; near-zero sample rank correlation is not evidence of population independence, and the two positive marginal correlations do not establish equivalence or incremental benefit. The correlations and interval bounds are rounded as shown.

Excluding occupancy >100% removes YXB096, YXB103 and YXB104 from the full eligible set, and YXB103/YXB104 from the lower subset. In the remaining full panel of ten peptides, timing–pKD and abundance–pKD remain positive at 0.358 and 0.309, respectively. In the lower subset of six peptides, the correlations are 0.314 and 0.771: the timing-minus-abundance difference changes from +0.119 to −0.457, with abundance ahead in all six subsequent family omissions (differences −1.100 to −0.100). This sensitivity convention does not establish that the excluded measurements are wrong; it shows dependence on particular flagged measurements. The stricter provider-comment rule did not change lower-subset membership. In the full eligible affinity panel, the abundance-adjusted partial rank association is 0.464, with an exploratory family-bootstrap 95% interval of −0.254 to +0.877; it is a linear adjustment of midranks, not a predictive improvement estimate.

Fit-residual QC was unavailable. The reference C5-IN-1’s reported rates imply KD approximately $2.15 \times 10^{-6}$ M, whereas its reported kinetic KD is $3.20 \times 10^{-9}$ M. This inconsistency remains unresolved; no correction or control normalization was applied. Manual nomination, non-random endpoint availability, family dependence, timing-training exposure and these assay limitations constrain interpretation. Separate kinetic fits and alternative standard-buffer assays are provided as context in Table S7; they are neither substitutes for missing affinity values nor independent experimental confirmation.

#### the MET evaluation

We used E14 and E12 peptide counts from Supporting Information 2 of Zhao et al. (2025). We followed the family construction and eligibility rules in main-text §2.1, using the total count of peptides in the intended 17-residue format as each round’s denominator. Omitting the initiator left 16 residues for modeling. Rounds 1–3 and 4–7 defined the early and later classes, respectively, based on the increase in recovery at round 4 (Zhao et al., Figure S3).

Within-library prediction used five repeats of fivefold family-level cross-validation. The highest AP across 31 configurations was compared with the maxima from 200 label permutations within each library. For transfer, the position-specific trimer model ($C = 0.1$) was fitted to all eligible families in one library and applied unchanged to the other. Each test subset in main-text Table 5 used its own reference from 200 permutations of the test labels with scores fixed. Separate pilot sensitivity checks used 10,000 permutations and examined peak-read-stratified evaluation and an alternative round denominator that included all assigned peptide reads.

The F–II core tally used one representative per eligible family. A carrier had the `(Y/F)DSK` core at residues 7–10, counting the initiator. The numbers below are later-peaking families divided by eligible families in each group. In E14, for the 50–199, 200–999 and 1000+ peak-read bands, carrier counts were 18/27, 6/6 and 8/8, compared with 174/387, 94/98 and 31/31 for noncarriers. In E12, the corresponding counts were 0/1, 0/0 (no eligible carriers) and 3/3 for carriers, versus 8/74, 12/34 and 14/17 for noncarriers. These tallies are descriptive.

### Supplementary Notes

#### Note S1. The pilot prediction-assignment defect

An early pilot run shared a cross-validation-loop defect: scoring each fold overwrote the predictions for every family in that repeat, so approximately 80% of the rows labeled out-of-fold were in fact training-set scores (only about one fold per repeat, approximately 20%, was genuinely held out). The defect inflated the pilot APs and contaminated its label-permutation p-values, including the probe value cited for the configuration exclusion in Supplementary Methods. Regression tests confirmed that the corrected assignment scores each family only with the model from the fold in which it was held out; all main-text results come from that corrected evaluation. The contaminated pilot estimates are not used as evidence of generalization or statistical significance.

#### Supplementary Tables

The 50-read filter selects families with at least 50 aggregate reads in the round of their maximum read share. Read bands use the count in that same round, not the largest count across rounds. p95 denotes the 95th percentile of the corresponding shuffled-label APs. The two commonness-matched rows refer to grouping by the dimer and trimer frequency scores defined in main-text §2.4.

**Table S1:** Prespecified components and outcomes

| component | observed | threshold | outcome |
| --- | ---: | ---: | --- |
| 1. Overall family-separated AP after the 50-read filter above the max-null p95 | 0.2526 | > 0.1450 | **pass** |
| 2. 50–199 read band AP above that band’s null p95 | 0.0111 | > 0.1453 | **fail** |
| 3. 200–999 read band AP above that band’s null p95 | 0.0817 | > 0.1446 | **fail** |
| 4. 1000+ read band AP above that band’s null p95 | 0.5472 | > 0.1539 | **pass** |
| 5. Two-amino-acid commonness-matched AP above its null p95 | 0.2541 | > 0.1415 | **pass** |
| 6. Three-amino-acid commonness-matched AP above its null p95 | 0.2523 | > 0.1399 | **pass** |
| 7. Brier skill > 0 | 0.0553 | > 0.000 | **pass** |

Five of seven components passed. Both lower peak-round read-band components failed their prespecified tests, so the assessment was negative. This does not negate the detectable overall ranking or show that there is no sequence signal in the lower bands. It does mean the prespecified all-component requirements were not met.

The 50–199 band has only 9 late families among 1,041, limiting claims from that band. In the 200–999 band, AP did not exceed the mixed-band-training, full-label refitting threshold; the test did not detect a ranking, which does not establish that no sequence signal exists. Training only on families with at least 1,000 reads and shuffling test labels while holding the resulting scores fixed subsequently detected a ranking for that band under a different test. That result does not replace either prespecified read-band test.

Position-summed mean weights for the motifs in main-text Table 2 are shown for the original C5 series, C5 resequencing and the independent C5 replicate, averaged over the 25 cross-validation fits in each. All ten motifs keep their coefficient sign in all three datasets.

**Table S2:** Motif weights across the three C5 datasets. Series short forms: original series = original C5 series; resequencing = C5 resequencing; ind. replicate = independent C5 replicate.

| motif | original series | resequencing | ind. replicate |
| --- | ---: | ---: | ---: |
| GCR | +0.805 | +0.747 | +0.527 |
| EFP | +0.771 | +0.906 | +0.572 |

| motif | original series | resequencing | ind. replicate |
| --- | ---: | ---: | ---: |
| ARW | +0.724 | +0.763 | +0.167 |
| EYP | +0.646 | +0.671 | +0.209 |
| RIC | +0.601 | +0.647 | +0.283 |
| WEC | −1.136 | −1.044 | −1.187 |
| RWE | −0.998 | −0.817 | −0.921 |
| ECP | −0.769 | −0.623 | −0.689 |
| TRW | −0.490 | −0.492 | −0.237 |
| PRW | −0.415 | −0.336 | −0.109 |

The three §4.2 position-level examples keep their strongest signed placements in all three datasets; the mean coefficients at those placements are:

**Placement-level weights (strongest placement per motif).**

| motif (strongest placement) | original series | resequencing | ind. replicate |
| --- | ---: | ---: | ---: |
| GCR (residues 3–5, Cys 4) | +0.649 | +0.566 | +0.554 |
| WEC (residues 4–6, Cys 6) | −0.350 | −0.308 | −0.274 |
| ECP (residues 5–7, Cys 6) | −0.346 | −0.302 | −0.342 |

Correlations over all 8,000 position-summed weights against the original C5 series: Pearson 0.9633 and Spearman 0.9315 for C5 resequencing; Pearson 0.4179 and Spearman 0.1594 for the independent C5 replicate. Mean pairwise Jaccard of the per-fit top-20 motif sets: 0.5264 and 0.3565; mean pairwise Pearson across fits: 0.8568 and 0.8506.

**Table S3:** Family and peptide correspondence across C5 datasets. Original series versus resequencing compares the same physical samples at different sequencing depths; resequencing versus independent replicate compares separate selections.

| quantity | resequencing vs ind. replicate | original series vs resequencing |
| --- | ---: | ---: |
| matched prediction-eligible families | 98 | 2,918 |
| binary timing-label agreement | 93.9% | 99.4% |
| peak-round agreement | 88.8% | 99.3% |
| shared pool peptides | 1,869 | 146,145 |
| peptide binary agreement | 90.2% | 98.8% |
| well-supported binary agreement | 94.8% (400 peptides) | 99.3% (3,897) |
| well-supported peak-round agreement | 62.8% | 97.2% |
| round-7 top-10 peptide overlap | 4 | 10 |
| round-7 top-100 peptide overlap | 12 | 99 |
| round-7 top-100 family-leader overlap | 12 | 96 |

The two input pools’ $\geq$6-read subsets contain 9,803 and 9,121 peptides, none shared, with no overlap between their top-1,000 sets by reads. Among C5 resequencing’s round-7 top 20, five have an exact match and thirteen a match within five substitutions in the independent C5 replicate’s top 100.

**Table S4:** Sequence-representation comparisons across C5 datasets

| series | composition | position-free trimer | positioned trimer | positioned − composition (95% CI; p) | positioned − position-free (95% CI; p) |
| --- | ---: | ---: | ---: | ---: | ---: |
| original C5 series (§4.1) | 0.1913 | 0.2193 | 0.2526 | +0.0618 (+0.0270, +0.0996; < 0.005) | +0.0333 (+0.0076, +0.0601; < 0.005) |
| C5 resequencing | 0.1814 | 0.2095 | 0.2403 | +0.0587 (+0.0255, +0.0937; 0.0010) | +0.0308 (+0.0062, +0.0563; 0.0055) |
| independent C5 replicate | 0.1919 | 0.1661 | 0.1742 | −0.0162 (−0.0594, +0.0235; 0.77) | +0.0082 (−0.0125, +0.0296; 0.21) |

Each dataset was evaluated using the same composition-only, position-free trimer and position-specific trimer configurations reported in §4.1, fitted separately within each dataset. APs are mean-repeat held-out values, not newly selected winners in each series; the differences are paired family-bootstrap means over 2,000 shared resamples, with percentile 95% intervals and add-one one-sided p-values.

All rows use the original C5 series’ selected position-specific trimer configuration, fitted separately within each dataset. Read bands use counts at the maximum-share round. Family and late counts are distinct-family counts; band AP pools held-out predictions across repeats, as in §2.2. The thresholds come from the full-label refitting null, not the fixed-score test-label null used for cross-selection transfer.

**Table S5:** Read-support performance and overall ranking/reference context

| dataset | read band | families | late | band AP | full-label null p95 | AP exceeds threshold |
| --- | --- | ---: | ---: | ---: | ---: | --- |
| original C5 series | 50–199 | 1,041 | 9 | 0.0111 | 0.1453 | no |
| original C5 series | 200–999 | 1,154 | 42 | 0.0817 | 0.1446 | no |
| original C5 series | 1000+ | 738 | 308 | 0.5472 | 0.1539 | yes |
| C5 resequencing | 50–199 | 1,019 | 8 | 0.0088 | 0.1342 | no |
| C5 resequencing | 200–999 | 1,223 | 27 | 0.0379 | 0.1365 | no |
| C5 resequencing | 1000+ | 938 | 318 | 0.4957 | 0.1350 | yes |
| independent C5 replicate | 50–199 | 989 | 28 | 0.0865 | 0.1227 | no |
| independent C5 replicate | 200–999 | 1,017 | 22 | 0.0328 | 0.1165 | no |
| independent C5 replicate | 1000+ | 955 | 243 | 0.3284 | 0.1203 | yes |

Only the highest read band exceeds its threshold in every dataset. Failure to exceed these full-label thresholds does not establish absence of signal under every training population or null convention. Nor does this table repeat the full seven-component assessment in the two additional datasets.

**Overall ranking and count reference (original-series trimer configuration fitted separately in each dataset).**

| dataset | families | late fraction | selected-model AP | AP gain above late fraction | total-read reference AP |
|---|---:|---:|---:|---:|---:|
| original C5 series | 2,933 | 0.1224 | 0.2526 | 0.130 | 0.8268 |
| C5 resequencing | 3,180 | 0.1110 | 0.2403 | 0.129 | 0.8228 |
| independent C5 replicate | 2,961 | 0.0990 | 0.1742 | 0.075 | 0.7429 |

Overall model AP is the mean of per-repeat held-out APs. Its additive gain is calculated from unrounded AP and late fraction before rounding to three decimal places. The total-read reference ranks the same families using their observed counts; it is descriptive context, not a trained transferred predictor. Its larger AP is consistent with §3’s count-reference comparison.

The selected model’s overall and highest-band APs are smaller in the independent C5 replicate; weight agreement and stability are given in Table S2. Table S4 supplies the paired-bootstrap intervals and p-values for the representation comparisons, including both intervals crossing zero in the independent C5 replicate. Those intervals do not establish equivalence of the representations. A larger late count in the replicate’s lowest band does not, by itself, explain or remove its failed threshold comparison.

KD values are shown as reported by the assay provider. Timing scores and pKD are rounded for display. All listed peptides met the affinity eligibility criteria. “Lower” indicates membership in the lower-abundance subset defined in Supplementary Methods, including equality at the cutoff.

**Table S6:** Eligible peptides and lower-subset membership

| Peptide | Family | R7 reads | Timing score | Affinity KD (M) | pKD | Occupancy (%) | Lower |
|---|---:|---:|---:|---:|---:|---:|---|
| YXB093 | 287 | 71901 | 0.462368 | 4.00E-06 | 5.397940 | 76.4 | No |
| YXB095 | 406 | 47620 | 0.298883 | 1.07E-06 | 5.970616 | 91.7 | No |
| YXB096 | 121 | 44955 | 0.417863 | 1.68E-06 | 5.774691 | 133.4 | No |
| YXB097 | 25 | 39117 | 0.282185 | 4.31E-06 | 5.365523 | 64.3 | No |
| YXB099 | 411 | 24216 | 0.170620 | 1.09E-05 | 4.962574 | 42.1 | No |
| YXB101 | 105 | 23405 | 0.454809 | 1.88E-06 | 5.725842 | 70.5 | Yes |
| YXB102 | 473 | 23240 | 0.306647 | 2.16E-06 | 5.665546 | 80.7 | Yes |
| YXB103 | 502 | 17071 | 0.345836 | 1.74E-05 | 4.759451 | 176.5 | Yes |
| YXB104 | 872 | 16973 | 0.236311 | 6.20E-05 | 4.207608 | 172.1 | Yes |
| YXB105 | 502 | 9644 | 0.319529 | 2.81E-06 | 5.551294 | 49.1 | Yes |
| YXB107 | 108 | 7738 | 0.126302 | 2.44E-05 | 4.612610 | 42.6 | Yes |
| YXB108 | 561 | 7481 | 0.444408 | 1.23E-05 | 4.910095 | 91.7 | Yes |
| YXB111 | 630 | 4166 | 0.465584 | 2.85E-06 | 5.545155 | 49.7 | Yes |

All entries are descriptive Spearman correlations. The alternative standard-buffer assays are shown separately for each endpoint. Peptides overlap between conditions and endpoints; rows are not independent datasets. The comment-based sensitivity analysis excludes assays on the basis of the specified provider comments and retains the endpoint-specific estimated-value exclusions.

**Table S7:** Descriptive SPR correlations by subset and endpoint

| Population / endpoint | Peptides / families | Timing score–pKD | Abundance–pKD | Timing score–abundance |
| --- | ---: | ---: | ---: | ---: |
| Main affinity panel | 13 / 12 | 0.390 | 0.473 | −0.038 |
| Main affinity, comment-based exclusions | 13 / 12 | 0.390 | 0.473 | −0.038 |
| Main affinity, excluding occupancy >100% | 10 / 10 | 0.358 | 0.309 | −0.176 |
| Lower subset, affinity | 8 / 7 | 0.524 | 0.405 | −0.143 |
| Lower subset, affinity, comment-based exclusions | 8 / 7 | 0.524 | 0.405 | −0.143 |
| Lower subset, affinity, excluding occupancy >100% | 6 / 6 | 0.314 | 0.771 | −0.257 |
| Same synthesis setup, kinetic-fit endpoint | 17 / 16 | −0.132 | 0.537 | −0.029 |
| Alternative standard-buffer assays, affinity | 8 / 8 | 0.690 | 0.452 | 0.595 |
| Alternative standard-buffer assays, kinetic fit | 10 / 9 | 0.564 | 0.333 | 0.406 |

Family size is the number of member sequences. The table summarizes later peaks, defined by the peak-share label, among families meeting the 50-read prediction criterion. Read-band populations contain 1,041 / 1,154 / 738 families, including 9 / 42 / 308 later families, respectively. Of all constructed families, 60% peak in round 1 and 97.8% do not reach the 50-read prediction filter.

**Table S8:** Family size and peak timing in the original C5 series

| family size | families | late | late rate |
| --- | ---: | ---: | ---: |
| 1 member | 1,686 | 22 | 1.3% |
| 2–4 | 785 | 63 | 8.0% |
| 5–19 | 349 | 166 | 47.6% |
| 20+ | 113 | 108 | 95.6% |

Transfer fits on all families in the indicated training band. Its reference holds test scores fixed and shuffles labels in the test band. The last column is separate mixed-band-training context with a full-label refitting reference; it is not a paired superiority comparison. p95 is the indicated shuffled 95th percentile.

**Table S9:** Transfer between read bands in the original C5 series

| train band → test band | transferred AP | test-band null p95 | p | mixed-training within-band AP (its full-label null p95) |
| --- | ---: | ---: | ---: | ---: |
| 1000+ → 200–999 | 0.1237 | 0.0582 | $< 0.005$ | 0.0817 (0.1446) |
| 200–999 → 1000+ | 0.6685 | 0.4491 | $< 0.005$ | 0.5472 (0.1539) |
| 1000+ → 50–199 † | 0.0129 | 0.0389 | 0.348 | 0.0111 (0.1453) |
| 200–999 → 50–199 † | 0.0144 | 0.0281 | 0.294 | 0.0111 (0.1453) |

† The 50–199 band contains 9 later families among 1,041.

Nearest-leader distances provide descriptive proximity context, not exclusion tests. In the 1000+ → 200–999 direction, 15.4% of test leaders have a training leader within four substitutions, 0.8% at distance three, and the median nearest distance is five. In reverse, the corresponding fractions are 24.4% and 1.2%. Within-band proximity, excluding each leader itself, is 18.4% for 200–999 and 35.0% for 1000+, greater than the cross-band fractions. Distinct two-substitution families cannot have leaders within two substitutions. These measurements do not quantify the contribution of related sequences to the transferred ranking.

### Supplementary Figures

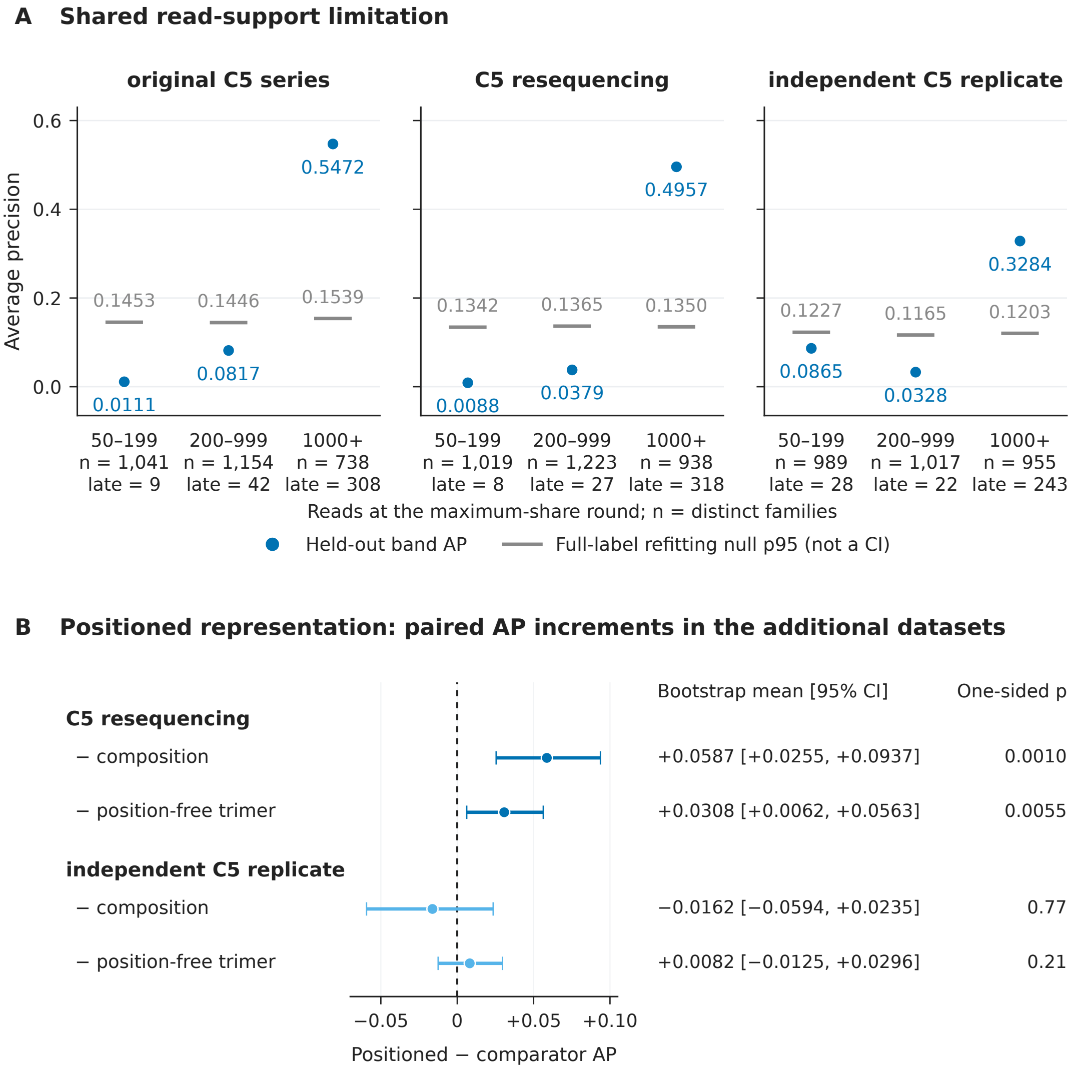



**Figure S1:** Read-support limitations and representation increments. AP denotes average precision; p95 denotes the 95th percentile of shuffled-label APs, not a confidence interval. **A,** Selected positioned trimer model APs in the 50–199, 200–999 and 1000+ bands of the original C5 series, C5 resequencing and independent C5 replicate, against each band’s full-label refitting null (Table S5). Family and late counts are distinct-family counts, not pooled repeat rows; bands use counts at the maximum-share round. Only the highest band exceeds its threshold in every dataset. Lower-band non-exceedance does not establish absence under every training/null choice; these comparisons do not repeat the seven-component assessment. **B,** Four paired family-bootstrap mean positioned-minus-composition or positioned-minus-position-free AP differences in C5 resequencing and the independent C5 replicate, with percentile 95% confidence intervals from 2,000 shared resamples (Table S4). Configurations are carried over, not newly selected winners. Both independent-replicate intervals cross zero; this does not establish equivalence or test protein-language-model superiority.
